# Ratiometric chemigenetic indicators map membrane tension from subcellular to tissue scales over time

**DOI:** 10.64898/2026.12.13.773115

**Authors:** Jormay Lim, Elie D. M. Huez, Rei Yagasaki, Zhaoyi Xu, J. Damon Hoff, Yong Qian, Peng Liu, Lirong Zheng, Dongqing Shi, Yixuan Wang, Yixiao Yan, Alexander Lee, Donglai Wei, Anne Draelos, Robert E. Campbell, Jianping Fu, Tyler R. Huycke, Michael T. Roberts, Changyang Linghu

**Affiliations:** Department of Cell and Developmental Biology, Medical School, University of Michigan, Ann Arbor, Michigan 48109, USA; Michigan Neuroscience Institute, University of Michigan, Ann Arbor, Michigan 48109, USA; Department of Otolaryngology, Head and Neck Surgery, Kresge Hearing Research Institute, Medical School, University of Michigan, Ann Arbor, MI, USA; Department of Molecular, Cellular and Developmental Biology, University of Michigan, Ann Arbor, Michigan 48109, USA; Department of Mechanical Engineering, University of Michigan, Ann Arbor, Michigan 48109, USA; Department of Biomedical Engineering, University of Michigan, Ann Arbor, Michigan 48109, USA; Single Molecule Analysis in Real-Time (SMART) Center, Department of Biophysics, University of Michigan, Ann Arbor, MI 48109, USA; Department of Chemistry, School of Science, The University of Tokyo, Bunkyo-ku, Tokyo, 113-0033, Japan; Key Laboratory of Multi-Cell Systems, Shanghai Institute of Biochemistry and Cell Biology, Center for Excellence in Molecular Cell Science, Chinese Academy of Sciences, University of Chinese Academy of Sciences, Shanghai, 200030, China; Department of Computer Science, Boston College, Boston, Massachusetts 02467, USA; Department of Computational Medicine and Bioinformatics, Medical School, University of Michigan, Ann Arbor, MI, USA; Core Research for Evolutional Science and Technology (CREST), Japan Science and Technology Agency (JST), Chiyoda-ku, Tokyo 102-0076, Japan; CERVO Brain Research Centre and Department of Biochemistry, Microbiology, and Bioinformatics, Université Laval, Québec, Québec, G1J 2G3, Canada; Rogel Cancer Center, University of Michigan, Ann Arbor, Michigan 48109, USA

## Abstract

Cells generate, sense, and respond to membrane tension in many cellular and tissue processes, yet microscopy typically resolves membrane structure without reporting the tension it bears. We introduce SurForce, a family of ratiometric chemigenetic membrane tension indicators based on FRET between eGFP and a HaloTag ligand dye. SurForce is sensitive to endogenous membrane tension within the physiological range and can be imaged across cells and tissues over time under conventional light microscopy. The ratiometric readout normalizes for indicator expression level and membrane deformation, so that tension can be compared across subcellular regions, between cells, and over time. Calibration with optical tweezers in live cells revealed an approximately linear relationship between tether pulling force and FRET ratio over a range of tens of piconewtons. On micropillar arrays, SurForce mapped tension across suspended and substrate-contacting membrane regions of the same cell and showed that the tension was higher in the suspended regions. In developing neurons, SurForce resolved a tension gradient that decreased from the soma toward distal neurites, steepened distally, and evolved over days in culture. In developing colon epithelia, SurForce revealed an apical-to-basal tension gradient and stably reported the tension landscape at tissue and subcellular scales across ten hours of time-lapse imaging. Cells that subsequently extruded from the tissue, but not their neighbours, lost this gradient, and their overall tension dropped sharply as they changed shape. During epithelial folding, membrane tension was higher in the cells ending up in the fold troughs. SurForce maps membrane tension from subcellular to tissue scales over time, providing tension measurements to study diverse cellular and tissue processes.

## Main

Cells are mechanical systems as much as chemical ones. Membrane tension is a critical, dynamic mechanical property that cells generate, sense, and respond to in diverse cellular processes, and it has been shown to shape development and morphogenesis, mechanosensation, wound healing, cardiovascular function and neural plasticity ^1–5^. Disruption of membrane tension in these mechanobiological processes contributes to disease, including congenital disorders, immune dysfunction, fibrosis, cardiovascular disease, neurodegeneration, and cancer ^6^.

Membrane tension regulates mechanosensitive ion channels and receptors, shapes trafficking and curvature generation, and has been proposed to act as a long-range integrator of physiology ^1–3, 6^. The conditions under which the membrane serves as a long-range integrator remain to be elucidated, with tether pulling at a couple of sampled sites of a cell yielding distinct observations: tension imbalances have been reported to persist locally, leaving membrane domains mechanically independent ^7^, yet also to equilibrate across the entire cell within seconds of protrusion or contraction ^8^.

The subcellular organization of membrane tension is especially intriguing in developing neurons, which extend long, branched neurites, remodel them continuously, and coordinate events separated by hundreds of micrometers. A soma-to-neurite tension gradient has long been proposed to organize growth cone advance, branch initiation, and migration, yet how tension is spatiotemporally organized along this axis remains unclear. Tether pulling with optical tweezers in chick sensory neurons revealed retrograde membrane flow from growth cone to soma, implying a negative spatial gradient in tension from soma to growth cone ^9, 10^. In migrating neurons, however, tension has been reported to be relatively homogeneous across the soma and leading process, rising with process extension rather than varying along it ^11^. Tension also propagates rapidly along axons yet not into dendrites of the same neuron, indicating that mechanical behavior can differ sharply between compartments of a single cell ^12^.

Related questions arise in epithelia, where cells elongate, fold into tissues, stratify, undergo epithelial-to-mesenchymal transitions, or extrude during organ development ^13^. Since elongated epithelial cells are polarized, their asymmetric cytoskeletal distribution suggests subcellular heterogeneity in membrane tension ^14, 15^. Eisenhoffer et al. studied epithelial cell extrusion in fixed sections of human colon tissue ^14^ and proposed that cell crowding-induced compression forces promote extrusion, and supported this hypothesis through experiments in zebrafish epidermis and fin edges. Krueger et al. reported a local tug-of-war competition model between cells in intestinal epithelium via dynamic actomyosin networks generating intercellular tension that controls cell extrusion ^15^. Spatiotemporal measurement of membrane tension across tissue would enable direct investigation of these tension-based models of the cell extrusion process in the intestinal epithelium and beyond ^14, 15^. An ideal tool to study these processes would provide membrane tension measurements that are spatially continuous across the cell surface, sustained over long durations relevant to cell and tissue physiology, calibrated to a physical force scale, without mechanical perturbation to the cell, and accessible with conventional light microscopy.

Existing approaches each meet some of these requirements, with distinct features. Optical tweezers-based tether pulling and atomic force microscopy provide the field’s most rigorous force measurements but require specialized instrumentation, sample one subcellular location at a time with a relatively low throughput, and often perturbative ^16, 17^. Fluorescence lifetime probes such as Flipper-TR report passively and continuously across the membrane, sensing mechanical compression within the bilayer through planarization of the flipper mechanophore, but are also sensitive to non-tension lipid order and lipid packing, with unwanted signal inversion near phase separation, and the probe partitions into lipid membranes indiscriminately rather than being targetable to genetically defined cells ^18, 19^. Methods for genetic targeting of fluorescence lifetime probes have been reported ^20^, but the lifetime readout still requires fluorescence lifetime imaging microscopy (FLIM) instrumentation. Optical elastography methods such as Brillouin microscopy map cellular compressibility label-free and without contact, reporting the high-frequency longitudinal modulus of a probed volume ^21^. While useful for assessing overall cell mechanical state, that volume is dominated by the cytoplasm, and the modulus therefore does not directly report membrane tension. Genetically targetable reporters for membrane tension, built from membrane-tethered elastic linkers, mechanosensitive channels, and receptors ^22–26^, can be read out on conventional microscopes and have been demonstrated in cultured cells, with one such reporter calibrated against membrane tension in pressure clamped cell-attached patches ^23^. A genetically targetable indicator of membrane tension across space and time in intact tissue remains to be established.

Here we introduce SurForce, a family of chemigenetic indicators of membrane tension for ratiometric readout across space and time with conventional light microscopy, working robustly across mammalian cell types in cell cultures and tissues. SurForce couples the mechanosensitive channel TREK1, which is sensitive to a physiologically relevant membrane tension range ^27, 28^, to an eGFP–HaloTag-ligand Förster resonance energy transfer (FRET) pair. The ratiometric FRET readout normalizes for indicator expression level and for membrane deformation that often accompanies mechanobiological processes, enabling tension comparisons across subcellular regions, between cells, and over time. SurForce can be genetically targeted and expressed from promoters of distinct expression levels ^29–31^, and is compatible with red to far-red HaloTag ligand dyes. Optical-tweezer calibration in live mammalian cells anchors the FRET ratio to tether pulling force over the tens-of-piconewton range, directly relating the optical signal to a physical force. Applying SurForce to cells on fibronectin-coated micropillar arrays resolved subcellular tension heterogeneity, with suspended membrane regions showing higher tension than regions in contact with the pillar tops. In developing hippocampal neurons, tension decreased from soma toward distal neurites, a gradient that steepened distally. The gradient became more pronounced over days in dorsal root ganglion (DRG) neurons. Finally, AAV-delivered SurForce1 in mouse embryonic colon tissue revealed higher membrane tension at the apical surface of elongated, polarized epithelial cells. In individual epithelial cells, the apical-to-basal gradient was lost and overall tension dropped sharply during the shape change that preceded extrusion, but not in neighbouring cells. Together these results establish SurForce as a force-calibrated membrane tension indicator that resolves the spatial organization and temporal emergence of membrane tension from subcellular to tissue scales.

## Results

### Design of SurForce

We first generated and screened a list of candidate designs, using various mechanosensitive ion channels and receptors as backbones, to identify which backbone could convert membrane tension in HEK cells into a robust FRET signal under conventional epifluorescence microscopy (Fig. 1, Supplementary Fig. 1–2 and Supplementary Table 1). Initially, using the FRET pair mCerulean3 and cp173Venus2 (a popular CFP/YFP FRET pair, referred to as “CY” in design names hereafter), we observed a mild hypotonicity-induced decrease in FRET ratio in hTREK1-CY (Supplementary Fig. 1). Designs with mechanosensitive GPCRs as scaffolds, including hPtHR1, hAT1R and GPR68, showed minimal or inconsistent FRET ratio changes under hypotonic stimulation, indicating that the tension-induced conformational changes of tested GPCRs were insufficient to produce a robust membrane tension readout (Supplementary Fig. 1). We then switched to a brighter FRET pair, eGFP and HaloTag7(L271E) (referred to as “GH(L271E)” in design names hereafter) with its ligand dye ^32^, and the results showed a stronger, more robust decrease in FRET ratio of the TREK1-based design under hypotonic stimulation (Supplementary Fig. 2b). In contrast, replacing hTREK1 with a short membrane anchor sequence (CAAX) as a negative control, or other GPCRs, such as hH1R, mGPR68 or hB2K, resulted in no significant FRET ratio change under hypotonic stimulation (Fig. 1b, 1d and Supplementary Fig. 1-2).

**Fig. 1:**
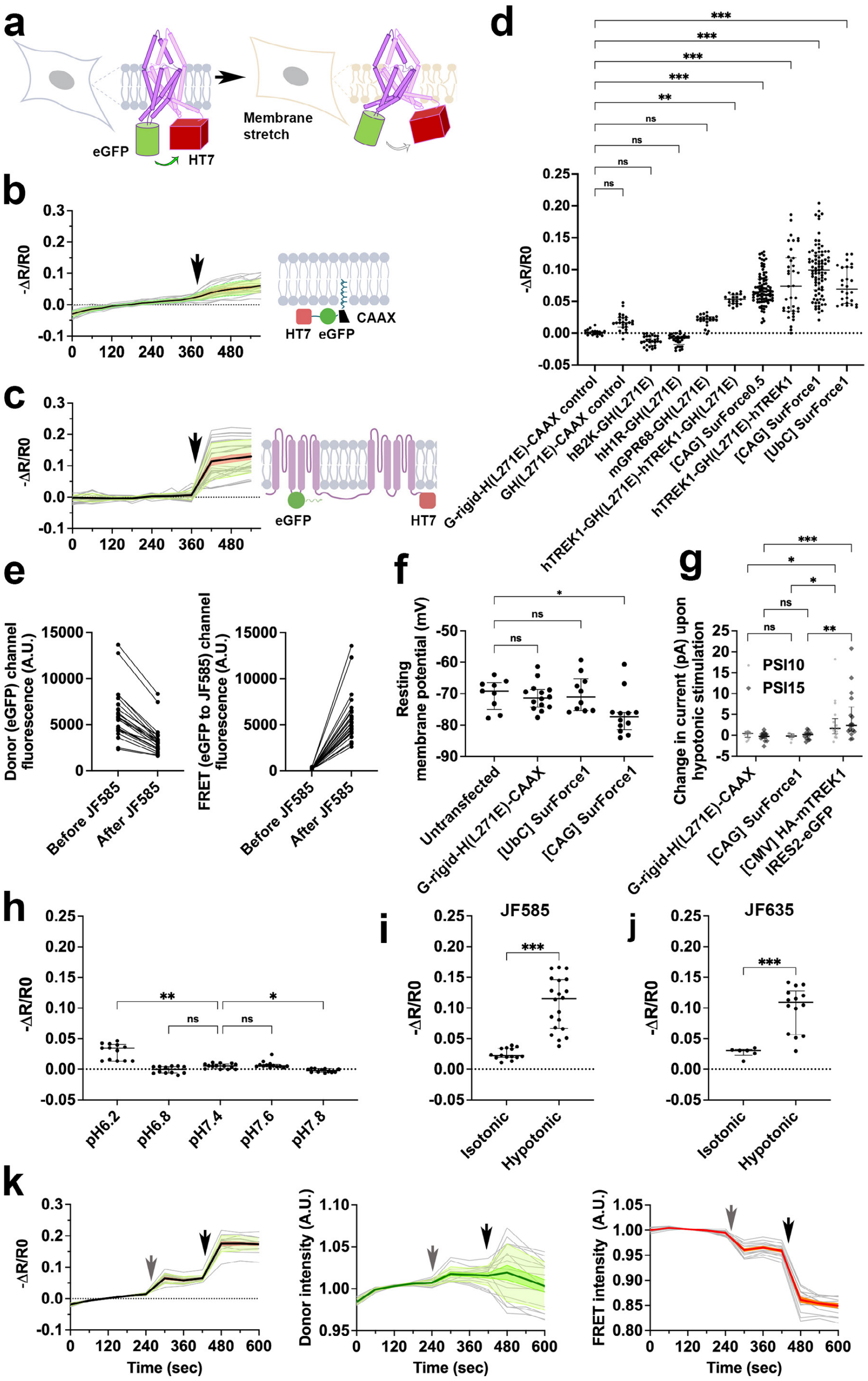
Design and screening of SurForce, a chemigenetic FRET indicator of membrane tension changes. **a,** Concept schematic of an indicator with TREK1 as backbone. Membrane-spanning helices carry an eGFP donor and a HaloTag7 (HT7) acceptor bearing a JF dye, for example JF585. A change in membrane tension alters the relative distance between the two fluorophores and thus the FRET signal, reported as the normalized change in FRET/donor ratio (−ΔR/R0). R0 is the pre-stimulation baseline in time. **b,** −ΔR/R0 over time for the membrane anchored control construct (schematic at right), in which both fluorophores are linked to a CAAX prenylation motif. Hypotonic stimulation was applied at the arrow (after 360 s). Gray traces, individual cells; black trace, mean; semi-transparent green shade ± SD; red shade ±SEM. n = 24 cells. **c,** −ΔR/R0 over time for the full transmembrane indicator bearing eGFP and HT7 on opposite ends (schematic at right). Hypotonic stimulation (arrow) produces a large, rapid rise in −ΔR/R0. Gray traces, individual cells; black trace, mean; semi-transparent green shade ± SD; red shade, ± SEM. n = 25 cells. **d,** Screen of candidate scaffolds. −ΔR/R0 for each construct: G-rigid-H(L271E)-CAAX (n = 20), GH(L271E)-CAAX (n = 25), hB2K-GH-L271E (n = 27), hH1R-GH-L271E (n = 29), mGPR68-GH-L271E (n = 22), hTREK1-GH-L271E–hTREK1-GH-L271E (n = 20), CAG-SurForce0.5 (n = 86), hTREK1-GH-L271E-hTREK1 (n = 37), CAG-SurForce1 (n = 83) and UbC-SurForce1 (n = 26). Each point is from one cell; horizontal bars, median ± interquartile. Kruskal-Wallis test; ns, not significant; **p < 0.02; ***p < 0.001. **e,** Validation of the FRET pair by HaloTag labeling with JF585. Donor (eGFP) fluorescence decreases (left) and FRET-channel fluorescence increases (right) after JF585 addition, consistent with energy transfer. Each line is one cell; ***p < 0.001, Wilcoxon. n = 24 cells. **f,** Resting membrane potential of untransfected cells (n = 9) versus cells expressing G-rigid-H(L271E)-CAAX (n = 14), UbC-SurForce1 (n = 10), and CAG-SurForce1 (n = 12). CAG-SurForce1 expressing cells were significantly hyperpolarized. Each point is one cell; median ± interquartile. Kruskal-Wallis test; ns, not significant; *p < 0.05. **g,** Change in current upon hypotonic stimulations (10 and 15 PSI) for G-rigid-H(L271E)-CAAX (n = 15), CAG-SurForce1 (n = 12), and CMV-HA-mTREK1-IRES2-eGFP (n = 17). Only mTREK1 produced a significant increase in current. Each point is one cell. ns, not significant; *p < 0.05; **p < 0.02; ***p < 0.001. **h,** pH sensitivity of SurForce. −ΔR/R0 measured at pH 6.2 (n = 13), 6.8 (n = 12), 7.4 (n = 14), 7.6 (n = 13), and 7.8 (n = 12). Each point is one cell; median ± interquartile; Kruskal-Wallis test; ns, not significant; *p < 0.05; ***p < 0.001. **i, j,** Hypotonic response of the indicator read out with different HaloTag ligands. −ΔR/R0 under isotonic versus hypotonic conditions using JF585 (**i**) (n = 14, 20) and JF635 (**j**) (n = 6, 14); hypotonic stimulation produced a significantly larger negative −ΔR/R0 in both. Each point is one cell; ***p < 0.001. **k,** Simultaneous ratiometric and single-channel readouts during two sequential doses of hypotonic stimulation (gray arrow, first dose with 1X volume, after 240 s; black arrow, second dose with 2X volume, after 420 s). Left, FRET ratio (−ΔR/R0); middle, normalized donor (eGFP) intensity, which rises; right, normalized FRET-channel intensity, which drops. The opposite trends of FRET and donor intensities confirm that the −ΔR/R0 change reflects genuine anti-correlated donor/acceptor behavior. Individual cells in gray; bold trace, mean; semi-transparent shades ± SEM/SD. n = 15 cells.

Across these designs, TREK1 emerged as a backbone that consistently reported the largest FRET ratio change in response to hypotonic swelling (Supplementary Fig. 2a-2b). We named this design SurForce0.5 (Supplementary Table 2), which contains a hTREK1 monomeric subunit as its backbone. Notably in this design, we truncated the C-terminal region of TREK1, which contains its protein kinases regulatory and protein-protein interaction sites ^33, 34^, to eliminate these unwanted interactions beyond its role as a tension indicator. Since a TREK1 monomer may theoretically either homodimerize or heterodimerize with other two-pore domain potassium channels (K2P) such as TREK2 or TRAAK, we further screened backbones that directly fuse two hTREK1 monomers, with different insertion sites for the FRET pair. Of these, a hTREK1 dimer fused in tandem by a flexible linker, with eGFP and HaloTag7 positioned at the first intracellular loop and at the truncated C-terminus, respectively, produced the largest and most reproducible response, with a median FRET signal change of 10% (Fig. 1c and 1d). We refer to this design with a tandem dimer of hTREK1 as SurForce1 (Supplementary Table 2) throughout the paper (Fig. 1c, 1d, and Supplementary Video 1). A schematic model illustrates the predictions of how protein conformational changes increase the donor-acceptor separation and thereby lower FRET (Fig. 1a). We also tested a JF-dye-free configuration by using the mClover3-mRuby3 FRET pair, but this reduced the FRET ratio change to less than 5% (Supplementary Fig. 2e).

**Fig. 2:**
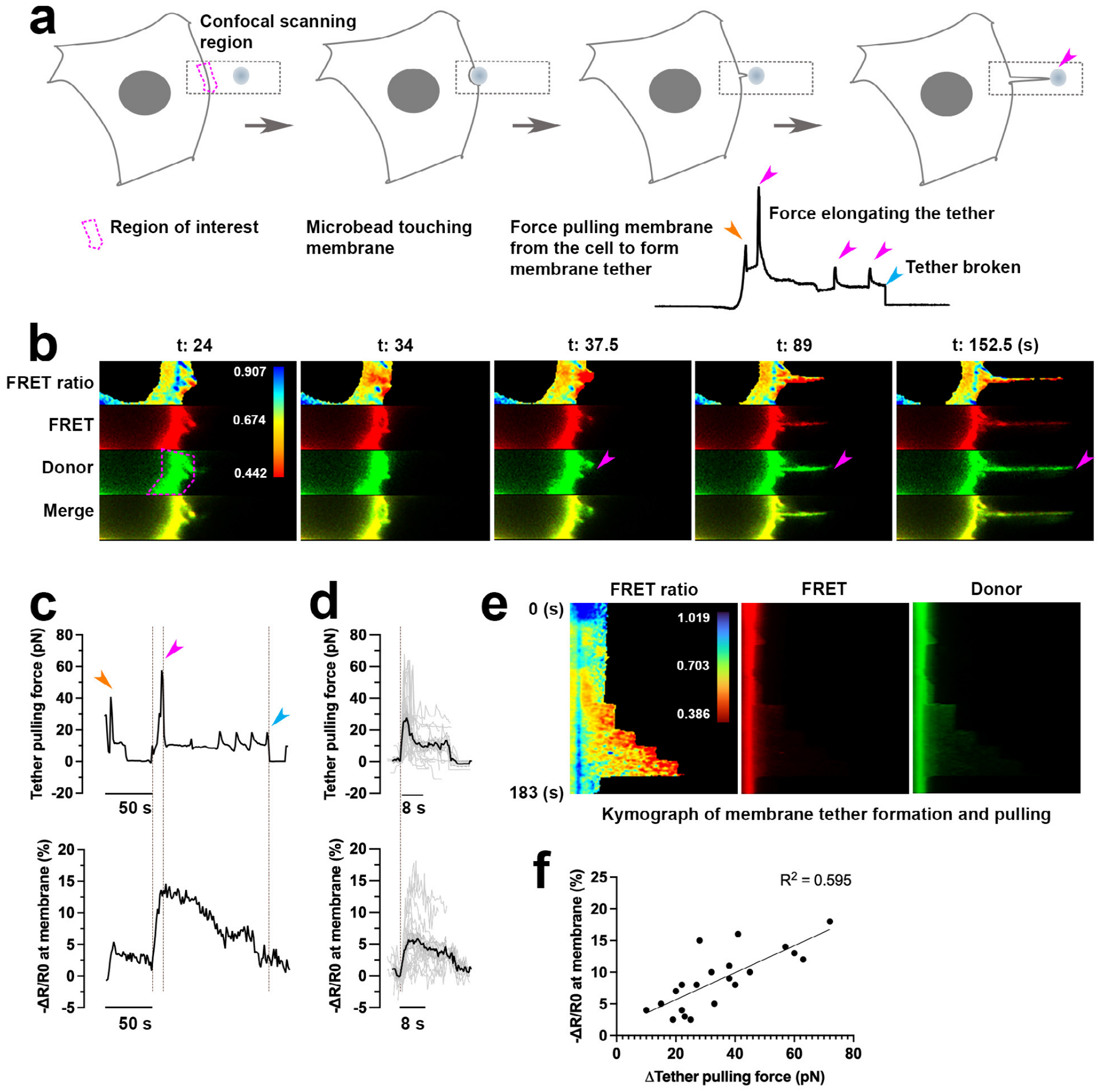
CAG-SurForce1 reports the optical tweezer induced membrane tension changes. **a,** Schematic of the combined optical tweezer tether pulling and confocal scanning assay. A confocal scanning region (dashed box) containing the region of interest (ROI; magenta dashed outline) at the cell membrane is imaged while an optically trapped microbead (light blue circle) is brought into contact with the plasma membrane. Retracting the bead by pulling the membrane forms a membrane tether (orange arrowhead), which is then elongated by tether pulling force (magenta arrowheads) until it breaks (cyan arrowhead). The representative tether pulling force trace at right shows these successive events. **b,** Representative time-lapse confocal imaging of the indicator during tether formation, displayed as FRET ratio (pseudocolor; scale 0.442–0.907), FRET channel (red), donor channel (green), and merge (yellow). The ROI is tracked from the plasma membrane (frame 1) to the tether root (frame 2) and along the extending tether (magenta arrowheads). **c,** Representative simultaneous measurements of tether pulling force (pN; orange and magenta arrowheads, peak force at tether formation; cyan arrowhead, tether rupture) and SurForce −ΔR/R0 at the plasma membrane (%) over time. Dashed vertical lines mark the tether formation onset, peak force, and tether rupture. **d,** Peak event-aligned averages across experiments (aligned to tether formation onset; dashed line). Tether pulling force and −ΔR/R0 at the membrane were plotted. Peak events that initiated before a preceding event decaying back to baseline were excluded from the averaged waveform plots. Gray traces, individual experiments; black trace, mean. n = 18 peak events. **e,** Representative kymograph of membrane-tether formation showing the FRET ratio (pseudocolor; scale 0.386–1.019), FRET (red), and donor (green) channels. **f,** Correlation between the indicator response and the applied force. −ΔR/R0 (%) at the membrane plotted against the change in tether pulling force (ΔForce, pN); each point is a peak event, and the line is a linear regression (membrane, R² = 0.595). n = 21 peaks from 17 cells.

Mutational perturbations of pore-lining residues and alternative FRET-pair configurations further established the sensitivity and robustness of the TREK1-based SurForce design (Supplementary Fig. 2d). Interestingly, certain mutations at the pore-lining residues that were previously reported to block TREK1 channel conductance still reported mild FRET signal change upon hypotonic stimulation that were significantly lower than that of the non-mutated TREK1. Across all designs, quantitative comparison of FRET changes before and after hypotonic stimulation confirmed that TREK1-based constructs reported significantly higher FRET ratio changes than those from GPCR-based designs, while the same FRET pair fused to a CAAX membrane anchor via a rigid or flexible linker as negative control designs did not report significant FRET ratio changes significantly different from the baseline (Fig. 1d).

Acceptor labeling with HaloTag ligands confirmed bona fide FRET within the SurForce1 molecule and verified that its fluorescence ratio changes reflect genuine donor-acceptor coupling. Upon acute addition of the HaloTag ligand JF585, CAG promoter driven SurForce1 (CAG-SurForce1) expressing cells showed a robust increase in FRET fluorescence (under the excitation light of the donor and emission collection of the acceptor) accompanied by a significant decrease in donor GFP fluorescence, consistent with efficient energy transfer between the fluorophores (Fig. 1e and Supplementary Fig. 3). In contrast, adding DMSO alone had negligible effect in acceptor, donor, and FRET fluorescence (Supplementary Fig. 3). These results confirm that the donor-acceptor pair in SurForce1 undergoes bona fide FRET upon acceptor labeling, consistent with the opposite signal changes observed in the FRET and donor signals of the indicator in response to stimulation (Fig. 1k and Supplementary Fig. 2b).

### Operational range and physiological compatibility of SurForce1 as a membrane tension indicator

We next characterized the operational range in which SurForce1 reliably reports membrane tension changes, and whether it perturbs neuronal membrane properties. Because TREK1 is a potassium leak channel, we first examined whether SurForce1 expression and activation alter cellular electrophysiological properties (Supplementary Fig. 4). When SurForce1 expression was at a modest level driven by the UbC promoter (UbC-SurForce1), the resting membrane potential did not differ significantly from that in either G-rigid-H(L271E)-CAAX expressing or untransfected neurons (Fig. 1f). On the other hand, the resting membrane potential was more hyperpolarized in primary neurons expressing SurForce1 at a high level under the strong CAG promoter than that in neurons expressing G-rigid-H(L271E)-CAAX as negative control (Fig. 1f). To further assess whether SurForce1 exhibits mechanically activated channel conductance, we compared hypotonicity-evoked currents in cells expressing wildtype mTREK1 or CAG-SurForce1. Hypotonic puff stimulation elicited a significant increase in current in HEK293T cells overexpressing mTREK1 (Fig. 1g), whereas HEK293T cells expressing CAG-SurForce1 exhibited no significant change in current relative to cells expressing the G-rigid-H(L271E)-CAAX negative control (Fig. 1g). These findings indicate that insertion of eGFP and HaloTag7 into the tandem TREK1 backbone abolishes its mechanically activated channel conductance, a desired property for a membrane tension indicator.

We further evaluated SurForce1 robustness across physiological pH and different HaloTag ligands to delineate conditions suitable for quantitative membrane tension imaging. Modest changes in extracellular pH over a physiological range of 6.8 to 7.6 produced little or no effect on its FRET signal (Fig. 1h). The characteristic hypotonicity-evoked FRET decrease was observed with two distinct HaloTag ligand dyes, JF585 and JF635, demonstrating compatibility with both red to far-red HaloTag ligands (Fig. 1i-1j). Together, these results identify SurForce1, a tandem TREK1-based construct, as a robust and specific membrane tension indicator and establish its suitability for subsequent quantitative calibration.

### Optical tweezer calibration establishes SurForce1 as a quantitative indicator of membrane tension

Hypotonic stimulation changes cell volume, osmolarity and membrane tension, so it serves here as a screen rather than a specificity test; tether pulling by optical tweezer, which applies force directly to the membrane, is used below to establish that the SurForce1 FRET response reports membrane tension itself (Fig. 2). To calibrate SurForce1 signals against tether pulling force quantitatively, we combined confocal FRET imaging with optical tweezer mediated membrane tether pulling in HEK293T cells expressing CAG-SurForce1. An optically trapped, concanavalin A-coated bead was brought into contact with the cell surface within the confocal scan region and then retracted to draw out a membrane tether, while tether pulling force and SurForce1 FRET were recorded simultaneously. Stepwise bead displacements produced stereotyped force traces: a rapid rise as each tether formed, relaxation to an equilibrium plateau as the bead stabilized, a small force peak at each successive step, and an abrupt drop at rupture; together delivering well-controlled mechanical perturbations. (Fig. 2a).

During stepwise tether formation and elongation, SurForce1 FRET ratios closely tracked the tether pulling force in time and returned toward baseline upon force relaxation or tether rupture in most of the cases (Fig. 2b-2c and Supplementary Video 2). These results indicate that the response was reversible and tightly coupled to the instantaneous force changes rather than to slow, irreversible photobleaching or signaling driven changes.

Across cells, graded increases in tether pulling force produced proportional changes in SurForce1 FRET ratio (Fig. 2c-2d and Supplementary Fig. 5). Kymograph analysis revealed FRET changes along the tether axis that scaled with the applied force (Fig. 2e), indicating that SurForce1 reports local increases in membrane tension. During elongation, the FRET ratio at the tether base gradually recovered, consistent with replenishment of membrane lipids from a reservoir ^35^.

To formalize the relationship between the SurForce1 readout at the cell membrane and optical tweezer measured force on the tether, we compiled tether pulling force and FRET ratio values from individual peak events across multiple cells. We defined a peak event as a rise in tether force of at least 10 pN above baseline as a clear membrane tether formed and was elongated. Later elongation steps that were more closely spaced or smaller in amplitude than these initial events were not included. Each cell tested yielded one or two peak events. Plotting peak −ΔR/R0 against the corresponding change in tether pulling force revealed a positive, approximately linear trend over the tested range (R^2^ = 0.595; Fig. 2f). We reasoned that the moderate R^2^ between the force on the tether (optical tweezer readout) and the tension response on the cell membrane (SurForce readout) may reflect heterogeneity in membrane mechanobiology properties across individual HEK cells responding to external mechanical perturbations ^36^. We next tested whether the SurForce readout alone contains sufficient information to reconstruct the force on the tether over time. We trained a joint convolutional-recurrent neural network to learn and model the simultaneous relationship between the temporal optical tweezer readout and the spatiotemporal SurForce readout. This model was highly predictive (mean R^2^ = 0.97 across cells) (Supplementary Fig. 6), showing that SurForce readout was sufficient to reconstruct the applied tether pulling force. Spatial-attribution analysis further identified membrane-loci with the highest positive relevance to the regressor (Supplementary Fig. 6). Together, these results establish that SurForce1 reports a membrane tension-correlated signal calibrated against tether pulling force.

### SurForce1 resolves subcellular landscape of membrane tension on topographical substrates

We then asked whether SurForce1 could resolve the microscale membrane tension landscape imposed by defined substrate topography using fibronectin coated PDMS micropillar arrays. We plated HEK293T cells expressing either CAG-SurForce1 or G-rigid-H(L271E)-CAAX on fibronectin coated PDMS micropillar arrays. Cells adhered only to the fibronectin-coated pillar tops, suspending their membrane across the interpillar gaps, as the Pluronic-passivated sidewalls and base were non-adhesive. (Fig. 3a). Fluorescence intensity in both donor and acceptor channels was higher at the pillar tops, a well-documented effect in membrane imaging on micropillars, for example GFP-CAAX imaging in U2OS cells ^37^. This likely reflects membrane deformation at the pillar tops, which places more membrane area, and therefore more fluorophores, within each pixel. An intensiometric readout cannot separate this effect from an actual change in tension. Because SurForce is a ratiometric indicator whose donor and acceptor fluorophores reside in the same molecule, both optical channels report the same fluorophore distribution, and the ratio is therefore insensitive to this effect. Fluorophore-conjugated fibronectin revealed the periodic pillar pattern beneath CAG-SurForce1 expressing cells, allowing us to map local −ΔR/R0 to substrate topography, here R0 is the mean ratio across the quantification region of interest, so −ΔR/R0 reports each region’s deviation from the average (Fig. 3b-3c and Fig. 3e-3f).

**Fig. 3:**
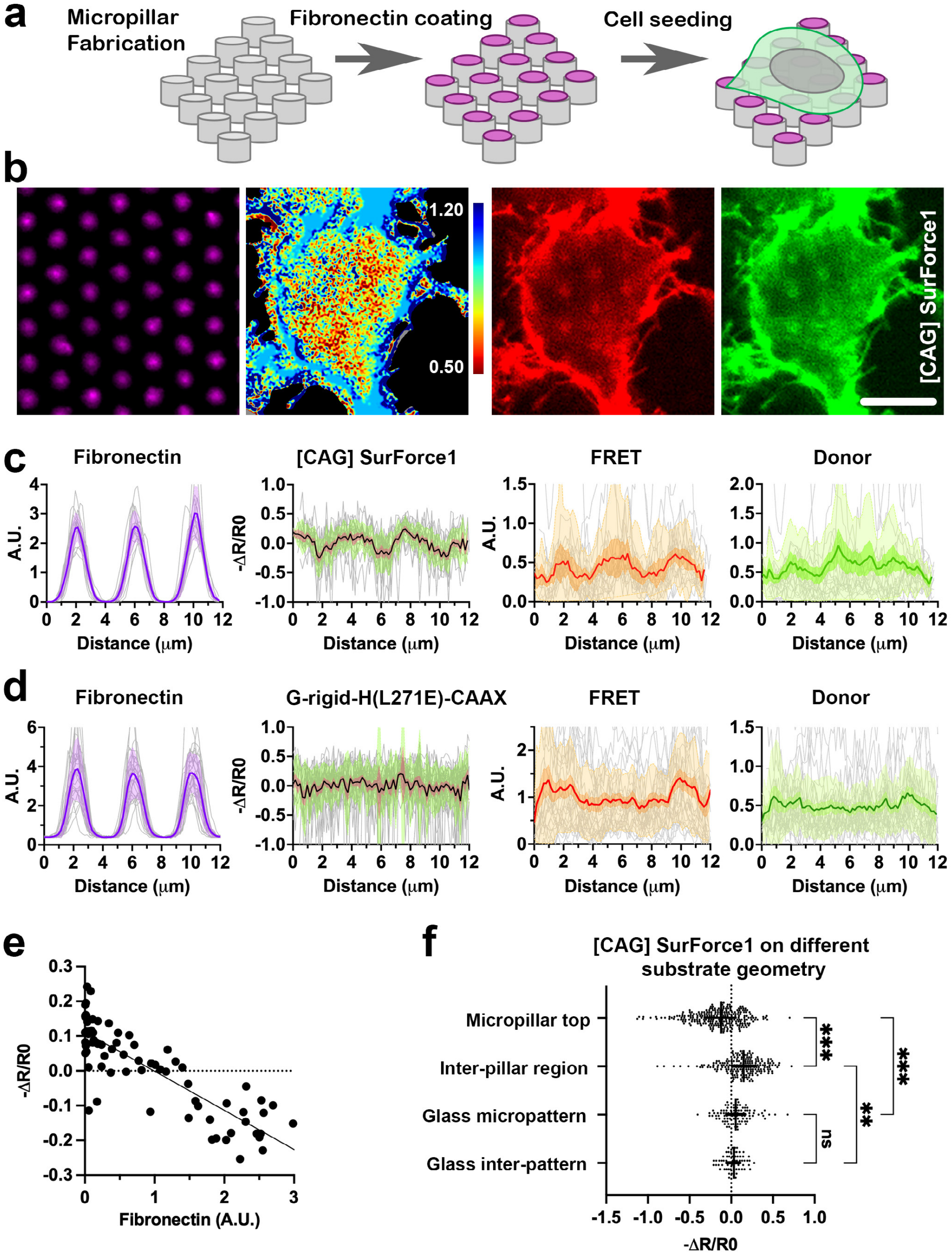
CAG-SurForce1 reports the static force generated by micropillar topography. **a,** Schematic of the micropillar assay. Micropillars are fabricated, and their tops are coated with Fibronectin (magenta) while the PDMS pillar sidewalls and bottom floor are treated with Pluronic to repel cell attachment. SurForce-expressing cells are seeded on the array so that the cell membrane engages the fibronectin-coated pillar tops. **b,** Representative confocal images of a CAG-SurForce1 expressing cell on the micropillar array. Fibronectin (magenta, marking the pillar tops), FRET ratio (pseudocolor from imageJ ratio plus), FRET channel (red), and donor channel (green). Scale bar, 10 µm. **c,** Line-scan profiles across the pillar array (over ∼12 µm encompassing 3 micropillar tops). Fibronectin intensity (left), −ΔR/R0 (FRET ratio), FRET, and donor. R0 is the mean ratio across the quantification of ROI. The FRET signal peaks at the fibronectin (pillar-top) peaks and −ΔR/R0 troughs there, indicating lower membrane tension over the tops of the micropillars. Gray traces, individual line scans; bold trace, mean; shaded bands, SD/SEM. n = 17. **d,** The same line-scan analysis for the membrane anchored control G-rigid-H(L271E)-CAAX, which lacks the membrane tension sensing backbone. −ΔR/R0 remains flat and does not track the fibronectin/pillar periodicity, confirming that the periodic signal in (**c**) is membrane tension dependent. Gray traces, individual line scans; bold trace, mean; shaded bands, SD/SEM. n = 25. **e,** −ΔR/R0 plotted against fibronectin intensity for CAG-SurForce1 on 2 µm tall micropillars. Low fibronectin intensity corresponds to the interpillar region and high intensity to the tops of the micropillars; −ΔR/R0 decreases with fibronectin intensity (i.e., membrane tension is lower on top of the pillars). Y=-0.1125X+0.1114. Goodness of fit R²=0.729. The slope deviates significantly from zero ***p < 0.001. n = 73. **f,** Scatter plots of the −ΔR/R0 for CAG-SurForce1 measured in four substrate regions: on top of 2 µm tall micropillars (n = 266), interpillar region (n = 206), micropattern on glass (n = 93), and inter-pattern on glass (n = 63). The FRET ratio is higher, or membrane tension lower at the tops of the micropillars than in the interpillar region, whereas in the zero-height controls the flat micropattern and inter-pattern regions on glass were not different from each other. Kruskal-Wallis test; ns, not significant; **p < 0.02; ***p < 0.001.

Ratiometric imaging across pillar tops and interpillar regions revealed that membrane tension, as indicated by SurForce1 −ΔR/R0 is inversely correlated with fibronectin marked topographic features. Line profiles drawn across cells on the pillar arrays showed that the SurForce1 −ΔR/R0 was consistently decreased at pillar tops relative to interpillar regions, whereas the donor intensity peaked with a slight offset from the FRET signal after normalization (Fig. 3b-3c). When we quantified the SurForce1 FRET ratio on individual pillar tops labeled with far-red HiLyte Fluor 647-conjugated fibronectin, SurForce1 −ΔR/R0 decreased with local fibronectin signal, at where the membranes are supported by the pillar tops (Fig. 3e). In contrast, the G-rigid-H(L271E)-CAAX control exhibited minimal modulation of FRET ratio across the pillar array and showed no significant correlation between −ΔR/R0 and fibronectin marked pillar-tops, indicating that simple substrate attachment or fluorophore redistribution does not account for the SurForce1 signal (Fig. 3d).

To further disentangle the contributions of topography and chemical adhesive patterning, we compared SurForce1 responses on pillar tops versus interpillar regions, and on fibronectin micropatterns printed onto flat glass versus non-patterned glass. The membrane tension, as reported by −ΔR/R0 of SurForce1, was the lowest at the tops of micropillars, intermediate on flat glass or micropatterned glass, and highest in the inter-pillar regions yielding a clear ordering of membrane tension across these microenvironments (Fig. 3f). A similar analysis using SurForce0.5 confirmed that TREK1 based indicators report a decrease of −ΔR/R0 at pillar tops, whereas GH(L271E)-CAAX controls remained largely insensitive to pillar position (Supplementary Fig. 7 and Supplementary Fig. 8). Analyses of TREK1 based and CAAX-anchored controls confirmed that SurForce specifically resolves topography dependent subcellular membrane tension landscape rather than simply reporting fluorophore distribution ^37, 38^.

Having established that SurForce reports both calibrated tether pulling force and substrate imposed spatial membrane tension landscape, we next applied the indicator to developing neurons to test whether membrane tension is spatially uniform or exhibits sub-cellular heterogeneity.

### Patterned membrane tension landscapes along soma-neurite axes during neuronal growth

To determine whether membrane tension is spatially patterned in the neuronal membrane, we mapped SurForce1 FRET ratios along soma to neurite axes in developing hippocampal neurons (Fig. 4). Ratiometric imaging revealed a non-uniform distribution of the FRET ratio along the soma to neurite axis (Fig. 4a-4b). At DIV9, distal neurites displayed a significantly higher FRET ratio than the proximal neurites (Fig. 4h). Tracing of the SurForce1 −ΔR/R0 (R0 here represents the FRET ratio at the soma membrane) along the neurites revealed the regional differences in membrane tension (Fig. 4c-4d). The proximal- to distal-neurite changes of membrane tension were similar at DIV9 and DIV11 (Fig. 4e). Although the membrane tension fluctuated along the neurites, paired analysis of SurForce1 −ΔR/R0 showed a significant drop from the proximal to distal neurites (Fig. 4f). The membrane anchored control GH(L271E)-CAAX showed no comparable gradient: paired proximal versus distal neurite measurements did not differ (Fig. 4g). The differences between proximal and distal neurites differed significantly between GH(L271E)-CAAX and UbC-SurForce1, confirming that the gradient is a genuine, SurForce1-reported feature rather than an expression or imaging artifact (Fig. 4h). Regions of interest for the soma, proximal, and distal compartments were defined from the donor channel (Supplementary Fig. 9), and the axon was identified in a subset of neurons by post-hoc immunostaining for the axon-initial-segment (AIS) marker Neurofascin-186 (Supplementary Fig. 12). A parallel analysis using CAG-SurForce1 reproduced the same compartmental pattern across five neuronal compartments, namely the soma, axon initial segment, distal axon, dendrites, and distal dendrites. The results show that the distal axons and dendrites exhibit significantly higher FRET ratios, thus lower membrane tensions, than the soma at both DIV9 and DIV11 (Supplementary Fig. 10 and Supplementary Fig. 11).

**Fig. 4:**
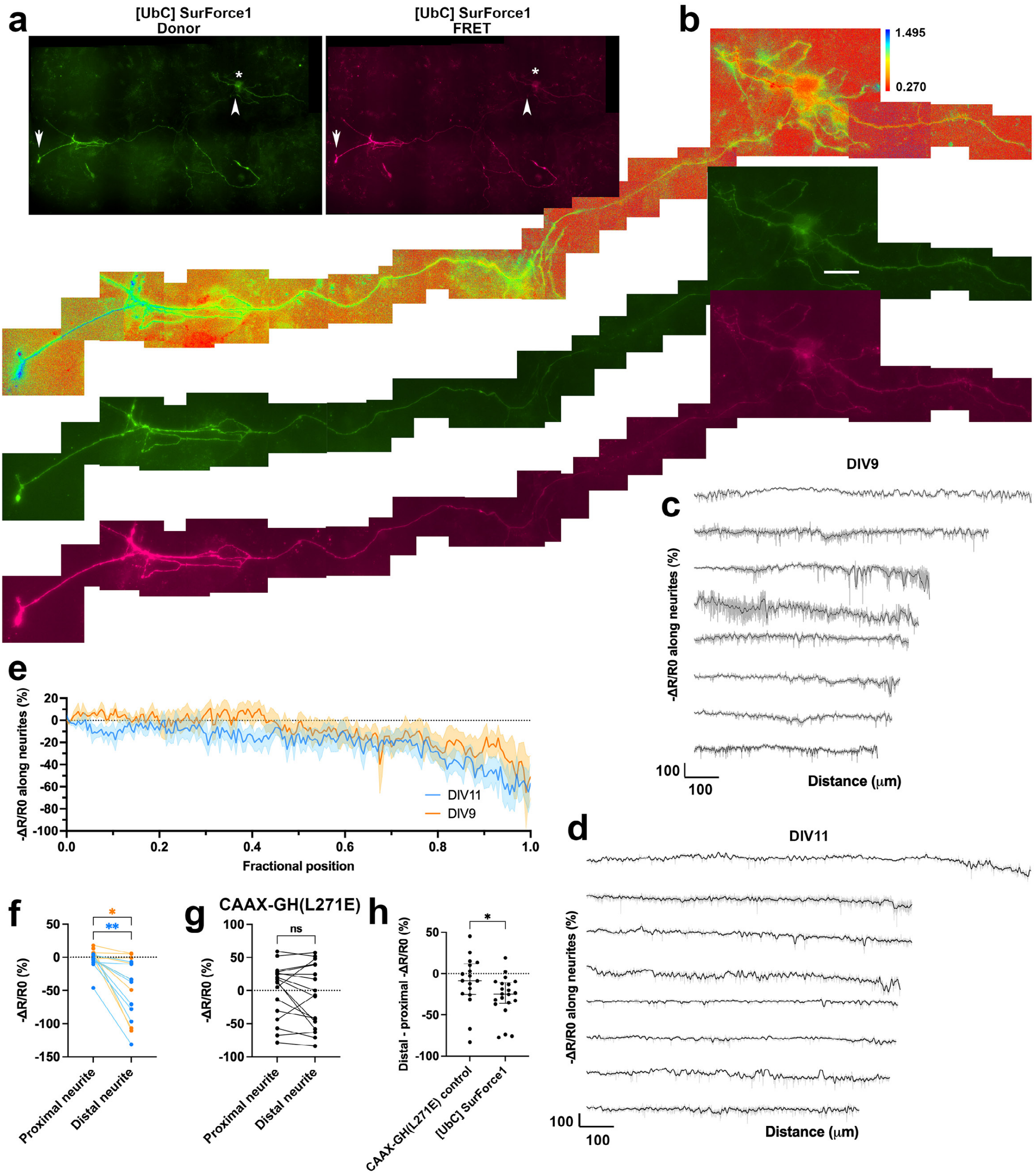
UbC-SurForce1 reveals a FRET ratio gradient along the neurites of hippocampal neurons that the GH(L271E)-CAAX control lacks. **a,** Representative ratiometric imaging of hippocampal neurons expressing UbC-SurForce1 at DIV9, shown as the donor fluorescent image (green), and the FRET fluorescent image (magenta). Arrows mark distal neurites, arrowheads mark proximal neurites, and asterisks mark the soma. **b,** Higher-magnification view of a representative UbC-SurForce1 neuron (imageJ ratio plus generated Ratio image, donor, and FRET images). Images from multiple regions were stitched to show the neurites extending from the soma to the growth cone. Donor fluorescence in green and FRET fluorescence in magenta. Scale bar, 50 µm. **c, d,** Tracing of the −ΔR/R0 from the soma, proximal neurite, to distal neurite for UbC-SurForce1 at DIV9 (c) and DIV11 (d). R0 is the mean FRET ratio at the plasma membrane of soma region. Each trace represents the longest neurite recorded for a neuron. Gray lines represent the raw recordings, while black lines represent the spike-filtered data. **e,** The length normalized curves tracing the −ΔR/R0, showing the median and shaded interquartile range along the neurites from soma to distal end. The pattern is similar comparing DIV9 (n = 8) to DIV11 (n = 8). **f,** Paired proximal- versus distal-neurite −ΔR/R0 for UbC-SurForce1; the two locations are significantly different. Each connected pair is one neuron; *p < 0.05, **p < 0.02. n = 16. **g,** Paired proximal- versus distal-neurite −ΔR/R0 for GH(L271E)-CAAX. Each connected pair is one neuron; ns, not significant. n = 17. **h,** The difference in −ΔR/R0 between distal and proximal neurites for GH(L271E)-CAAX (n = 17) versus UbC-SurForce1 (n = 21); the UbC-SurForce1 is significantly different from the control, indicating a genuine membrane tension gradient reported by the indicator. Each point is one neuron; bars, median ± interquartile; *p < 0.05.

We next examined neurites of the neurons that were isolated from the peripheral nervous system by tracking SurForce FRET ratios along individual DRG axons at successive developmental stages (Supplementary Fig. 13a). At DIV3, the FRET ratio decreased from soma to growth cone of the longer neurite, but variation in neurite length complicated interpretation of the SurForce1 −ΔR/R0 traces (Supplementary Fig. 13b), suggesting that membrane tension in young DRG neurites can either increase or decrease at this early stage. At DIV4, a clear spatial gradient emerged. The growth cone exhibited a modest but significant increase in FRET ratio relative to the soma, interpreted as a local decline in membrane tension at the neurite tip as the axon elongates (Supplementary Fig. 13c,13d and 14c). Quantitative analysis of the difference in membrane tension between the growth cone and the immediately adjacent shaft region revealed a modest but significant difference between DIV3 and DIV4 (Supplementary Fig. 13e). A parallel analysis using CAG-SurForce1 reproduced this developmental pattern of growth-cone membrane tension, including along intermediate axonal segments (100-300 µm from the soma), with a significant spatiotemporal interaction (Supplementary Fig. 14d, p = 0.0209).

Taken together, the central and peripheral neuron data demonstrate that developing neurites establish patterned membrane-tension gradients that evolve as processes elongate.

### SurForce1 reveals the membrane tension landscape and its dynamics during cell extrusion and epithelial folding in the developing colon

We next asked whether SurForce1 could resolve tension dynamics during a discrete morphogenetic event. To test this, we genetically delivered UbC-SurForce1 into mouse embryonic colon explants via adeno-associated virus 2 (AAV2) (Fig. 5a). SurForce1 labeled with JF585 revealed a heterogeneous distribution of membrane tension within the epithelium (Fig.5b and Supplementary Fig. 15). Notably, higher membrane tension was detected at the apical region of epithelial cells than at the basal region (Fig. 5b, 5d), and such an apicobasal tension gradient was maintained throughout the imaging window over hours (Fig. 5c). In addition, the subepithelial mesenchyme exhibited relatively low membrane tension (Fig. 5b). These findings demonstrate that SurForce1 quantitatively resolves the membrane tension landscape across subcellular space and between individual cells over time in a live, intact tissue.

**Fig. 5:**
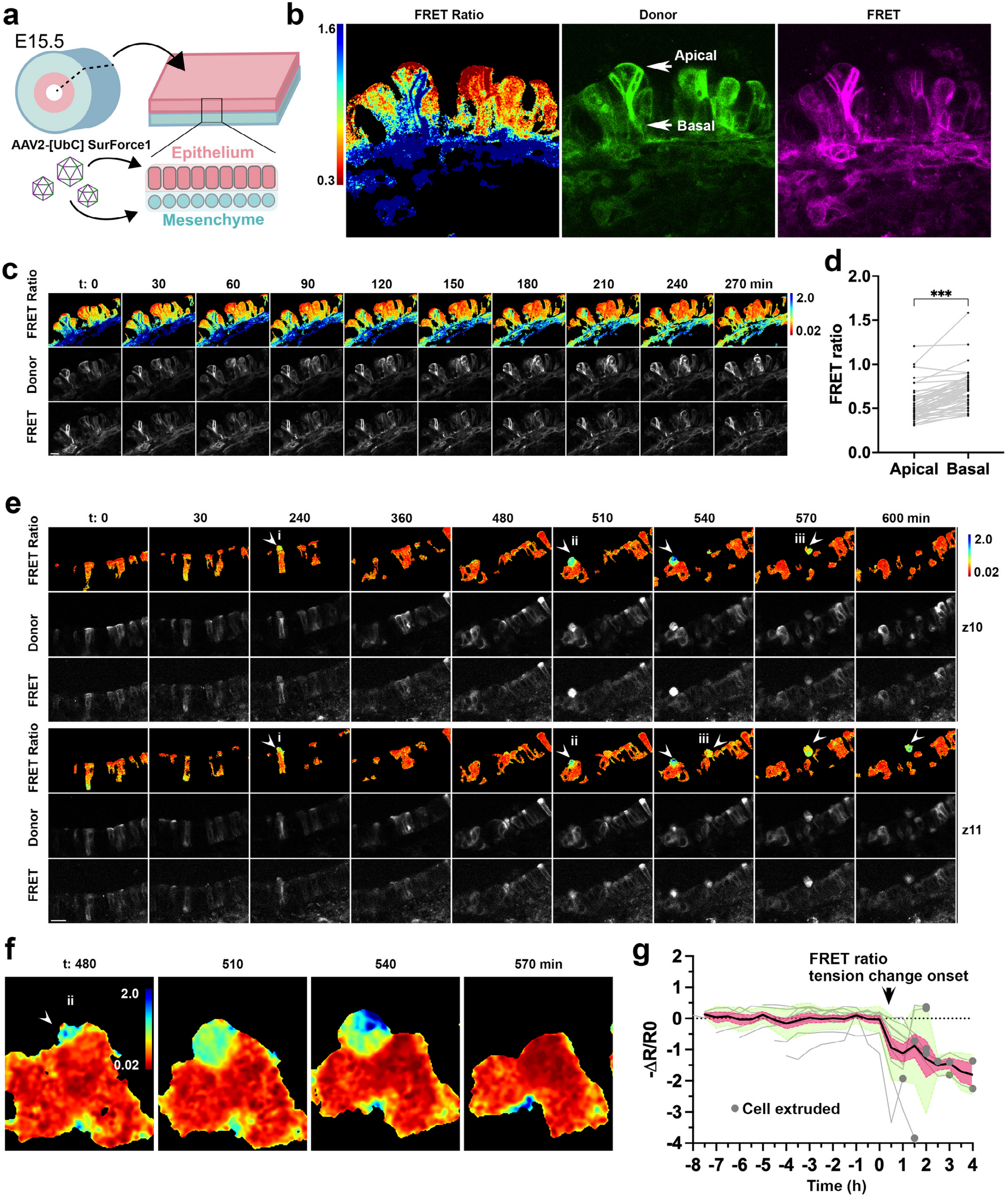
3D spatial distribution and temporal dynamics of membrane tension in mouse embryonic intestinal epithelial cells. **a,** Schematic illustrating epithelial cell orientation and the relationship between the epithelium and the underlying mesenchyme. The apical surface faces the intestinal lumen, whereas the basal surface faces the mesenchyme; lateral surfaces contact neighbouring epithelial cells. **b,** Representative FRET-ratio image and corresponding donor (green) and FRET-channel (magenta) images of the embryonic intestinal epithelium. Pseudocolors indicate the FRET ratio according to the adjacent color scale. **c,** Time-lapse images showing the FRET ratio and corresponding donor and FRET-channel signals over 270 min. **d,** Paired comparison of the FRET ratio between apical and basal region of the cells. Connected points indicate paired measurements. Wilcoxon test p < 0.001, n = 64 cells from 4 explants. **e,** Representative time-lapse images of epithelial cell extrusion over 600 min, shown at two adjacent optical sections (z10 and z11). For each section, FRET-ratio maps and the corresponding donor and FRET-channel images are displayed. Arrows highlight cells undergoing extrusion; three events were detected in this visual field during the imaging period. **f,** Magnified extruding cell ii showing lower membrane tension during the period of extrusion. More images of extruding cells are available in Supplementary Fig. 16-17. **g,** Time courses of the −ΔR/R0 response aligned to cell extrusion (0.5 h; arrow). Cell extrusion was defined as the time point at which the rounded cell rose above the apical surface of the epithelial layer. The gray circle marks the last time point at which the rounded cell was visible; by the next time point, it had disappeared completely from the field of view. R0 is the baseline FRET ratio before extrusion. n = 12. Neighbouring-cell controls are shown in Supplementary Fig. 16b.

SurForce1 stably reported the tension landscape at tissue and subcellular scales across 10 hours of volumetric time-lapse imaging and revealed the spatiotemporal signature of membrane tension in epithelial cells that eventually extruded from the tissue, and in their neighbours, before and during cell extrusion, a critical process in epithelial morphogenesis and homeostasis that has recently been reported to be regulated by mechanical forces ^14, 15^ (Fig. 5e-5f, Supplementary Video 3 and Supplementary Fig. 16-17). Aligning the FRET ratio change to the moment of extrusion revealed that membrane tension in extruding cells declined as apicobasal polarity was lost, and continued to fall as the cell changed shape and eventually left the epithelial layer (Fig. 5f and 5g). Neighbouring cells during the same time window showed no detectable change in membrane tension (Supplementary Fig. 16b), indicating that the tension change is specific to the extruding cell rather than its neighbours. These observations suggest that the decline in membrane tension precedes the morphological hallmarks of extrusion (Fig. 5g and Supplementary Fig. 16). In addition, as the epithelial layer folded into an undulating contour, cells with higher initial membrane tension than their neighbouring cells ended up in the fold troughs (Fig. 6a and Supplementary Video 4), while maintaining this higher tension throughout the folding process (Fig. 6b and 6c). Cells entering the fold trough appeared less apicobasally polarized (Fig. 6d). Collectively, these data demonstrate that SurForce1 enables the spatiotemporal monitoring of membrane tension dynamics in live, intact tissue.

**Fig. 6:**
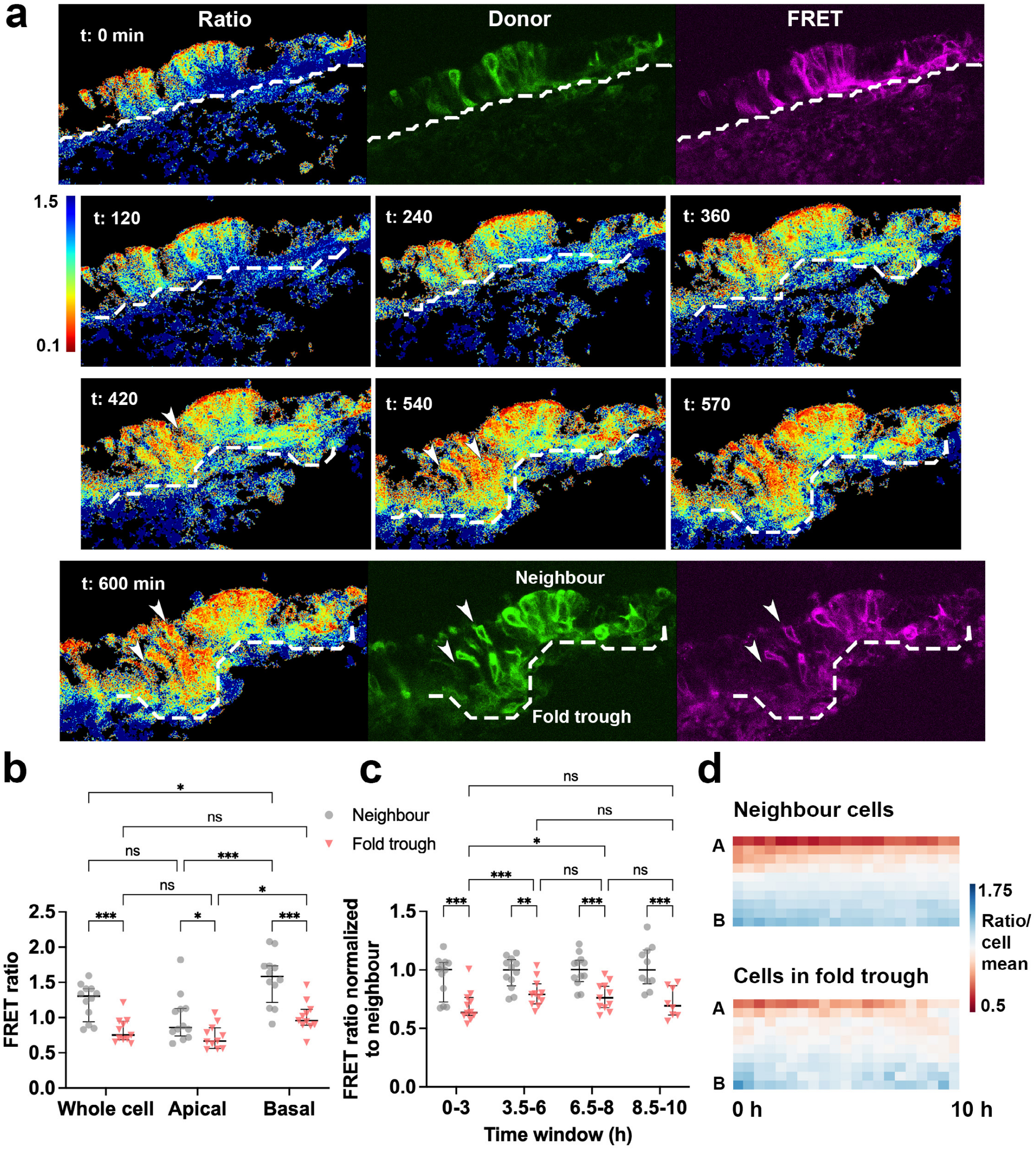
Spatiotemporal mapping of membrane tension as the embryonic colon epithelia give rise to an undulating contour. **a,** White dashed lines mark the epithelial-mesenchymal boundary, which is initially flat and begins to fold after ∼6 h of explant culture. White arrowheads indicate epithelial cells ending up in fold troughs. **b,** Ordinary two-way ANOVA with main effect analysis: comparing between the cells that end up in the fold troughs and the neighbouring cells. Each point is the FRET ratio value at the second time point (0.5 h) of one cell, either average from whole cell, or apical third, or basal third of the elongated axis of the epithelial cell. Multiple comparisons between groups: *p < 0.05, **p < 0.02, and *** p < 0.001. These images are from the same sample shown in Supplementary video 4. **c,** Two-way ANOVA analysis: each point is the FRET ratio value of one cell normalized to the mean of neighbour cells. Bars show the median and interquartile range of the data. Fold trough cells, n = 11 and neighbours cells, n = 12. Each cell was followed until it left the visual field. Two-way ANOVA (spatial group × time window) was fitted as a mixed-effects model (REML), so that cells without an 8.5–10 h value could be included. Both temporal factor and spatial factor have significant effects (p = 0.031 and p < 0.001 respectively). And there is a significant interaction of both factors (p = 0.038). Šídák’s multiple comparisons between groups (0–3 h p < 0.001, 3.5–6 h p = 0.006, 6.5–8 h p < 0.001 and 8.5–10 h p < 0.001). **d,** Kymograph of the FRET ratio along the apical (A)-basal (B) cell axis averaged from the cells found in the neighbouring region (top, n = 7-12) and the cells in fold troughs (bottom, n = 6-11). For each epithelial cell, the elongated axis is divided into ten segments. The FRET ratio of each segment is divided by the whole cell ratio at the time point.

## Discussion

In this study, we developed SurForce, a family of ratiometric chemigenetic indicators of membrane tension, built on TREK1 as a scaffold, for spatiotemporal readout from subcellular to tissue scales under conventional fluorescence microscopy. To be useful in biological study, a mechanosensitive optical tool favorably shows a stable pre-stimulation baseline, an immediate and dose dependent response to membrane perturbation, and a signal independent of sensor density, cell morphology, and motion artifact. SurForce meets all the criteria in the hypotonic stimulation screening experiments, and we characterized its performance and physiological compatibility, and calibrated its response by the optical tweezer. SurForce revealed the spatiotemporal membrane tension landscape, including across suspended and substrate-contacting membrane regions on micropillar arrays, from the soma toward distal neurites in developing neurons, and across the apicobasal axis in epithelial cells and before their extrusion in mouse embryonic colon tissue explants.

Simultaneous SurForce imaging and membrane tether pulling by the optical tweezer shows that SurForce’s FRET ratio response tracks tether pulling force in a graded, reversible manner over physiologically relevant tension ranges (Fig. 2c and 2f). Although this calibration provides a force-to-light relationship in HEK cells, it does not yet establish a universal conversion from FRET ratio to absolute membrane tension across distinct cell and tissue contexts. Future work could further calibrate the FRET ratio in diverse cellular contexts to establish such absolute force-to-light conversions in these contexts.

The micropillar array experiments further demonstrated that SurForce0.5 and SurForce1 resolve spatial landscape of membrane tension associated with microscale substrate topography. SurForce resolved that the membrane tension is higher in interpillar regions than at pillar tops, a subcellular spatial signature that is missing in readout under the same condition but with zero pillar height. Furthermore, readout from the CAAX-based negative control design with the same FRET pair under the same condition also showed no such spatial pattern. These results demonstrate SurForce’s capability to resolve subcellular membrane tension signatures and its utility in mechanobiology research of cells grown on patterned substrates ^37, 38^.

In developing hippocampal neurons and in DRG neurons, SurForce1 reported that the distal processes exhibited significantly lower membrane tension than the cell body and proximal processes. In DRG neurons, these differences became more pronounced over time, indicating a dynamic subcellular organization of membrane tension during development. These results, together with SurForce as a tool for direct tension measurement, provide a basis for reconciling the differing observations on whether distal neurites bear higher or lower membrane tension ^11, 12^, and for elucidating the dependence of subcellular tension signatures on cell type, developmental stage, and spatial compartment ^7, 8, 12^. Future work could combine perturbations with SurForce imaging to causally test whether these spatiotemporal tension patterns drive neurite growth, arise from it, or both.

Colon morphogenesis is driven by differential growth against the constraint of the smooth muscle layers, which generates compressive stress that buckles the mucosa into folds ^15, 39^. In the mature villus, epithelial renewal also requires coordinated cell movement and extrusion. Crowding-based models, developed largely in MDCK monolayers and the Drosophila notum, attribute extrusion to local compression, with Piezo1-dependent mechanotransduction implicated in vertebrate epithelia ^14, 40^. By contrast, Krueger et al. (2025) ^15^, found that local epithelial tension, rather than crowding controls extrusion at the villus tip. Laser ablation reveals local tension; optogenetic and myosin-II perturbations demonstrated that tension is causal, with mechanically weak cells being extruded. These observations challenge a purely crowding-driven explanation and motivate a model in which pulsatile actomyosin interactions contribute to extrusion. SurForce1 reports the membrane tension because TREK1 is gated by bilayer tension through the force-from-lipid mechanism, which is distinct from cortical actomyosin. Applied in the villus, it could therefore help disentangle the membrane contributions to cell extrusion during epithelial development.

Insertion of eGFP and HaloTag7 abolished mechanically activated current of the indicator backbone (Fig. 1g) ^27, 41^. Nevertheless, loss of mechanically activated current does not by itself establish physiological inertness, since high-level membrane expression of protein may perturb neuronal membrane electrophysiology ^42, 43^. In neurons, high expression of SurForce driven by the CAG promoter hyperpolarized the resting membrane potential, whereas UbC promoter-driven expression did not measurably perturb the membrane electrophysiological properties measured (Fig. 1f and Supplementary Fig. 4). Whether the hyperpolarization effect under CAG promoter-driven expression reflects a TREK1-specific effect or a general consequence of high-level membrane expression remains to be determined. Because neuronal electrophysiology is particularly sensitive to membrane protein levels, UbC promoter-driven expression of SurForce is thus recommended for use in neurons. Native TREK1 and TREK2 are regulated by calcium-dependent calcineurin signaling and C-terminal interactions associated with cytoskeletal remodeling ^44^. SurForce truncates distal regulatory regions of TREK1 and appends HaloTag7 at the C terminus to support its role as a membrane tension indicator ^45, 46^.

SurForce provides a ratiometric readout of membrane tension over time and from subcellular to tissue scales, offering a new way to investigate how membrane mechanics contribute to processes such as cell shape change, polarization, and morphogenesis in migrating cells, stem cells, epithelia, and organoids ^5, 8, 47–50^. SurForce complements cytoskeletal tension indicators by reporting tension in the plasma membrane ^51–55^. Integrating them together could enable studies on how membrane and cytoskeletal mechanics are coordinated across space and time. More broadly, the design strategy and calibration workflow presented in this work provide a framework for developing future mechanobiology indicators. We envision that the ratiometric indicator design, screening logic, donor-acceptor validation, physiological compatibility tests, and tether-based calibration can be applied to engineering other mechanobiology indicators.

## Materials and methods

### Cell culture and transfection

HEK293T/17 cells (CRL-11268, ATCC) were cultured in DMEM (Thermo Fisher Scientific, 10569044) supplemented with 10% FBS (Gibco) and penicillin-streptomycin (Gibco) in a humidified incubator at 37°C with 5% CO₂. Cells were passaged every 2 to 3 days before reaching 90% confluency, and all experiments were performed using cells within 10 passages.

Cells were transfected with plasmids of interest using the TransIT-X2 Dynamic Delivery System kit (Mirus Bio) according to the manufacturer’s recommended DNA to reagent ratio (0.5 μg DNA:1.5 μl TransIT-X2). Transfection mixtures were added to the culture medium and incubated for 1-4 h before replacement with fresh medium. Experiments were performed approximately 24 h after transfection.

For indicator screening experiments, 24-well glass-bottom culture plates were coated with 75 μl Matrigel prepared by diluting 250 μl Corning Matrigel into 12 ml DMEM. The Matrigel was allowed to form a meshwork in the cell culture incubator for 30 min. After the excess solution was removed and the surface was air dried for several minutes, cells were seeded at a density adjusted to achieve approximately 40% confluency. This relatively low confluency facilitated selection of suitable regions of interest for image analysis.

For optical tweezer experiments, Matrigel was applied to 30 mm × 22 mm coverslips (Corning) and immediately removed to leave only a thin residual layer. A thin Matrigel meshwork was necessary because a thicker layer interfered with microbead manipulation, whereas insufficient coating or coating prepared several days in advance compromised cell health during tether pulling experiments. The coated coverslips were rinsed with several drops of medium before cell seeding. In these experiments, cultures were maintained at approximately 20% confluency to provide sufficient space for microbead manipulation. To minimize overexpression at the time of measurement, the TransIT-X2 mixture was typically incubated with cells for only 1 h. Cells were then returned to standard culture medium, and indicator expression was verified microscopically before transfer to the optical tweezer facility.

### Plasmid preparation

Genes were synthesized by GenScript or Epoch Life Science and cloned into mammalian expression backbones. The resulting plasmids were transformed into E. coli (XL10-GOLD Ultracompetent Cells; Fisher Scientific, 50-125-094) and plated on LB agar containing carbenicillin disodium salt (50 μg/ml; Fisher Scientific). Single colonies were inoculated into culture tubes containing autoclaved LB broth supplemented with carbenicillin.

Plasmids were isolated from bacterial cultures using the QIAprep Spin Miniprep Kit (Qiagen) according to the manufacturer’s instructions. Plasmid concentrations were determined using a NanoDrop spectrophotometer. See Table 1 for the list of membrane tension indicator designs and constructs tested in this study. See Table 2 for the sequences of SurForce.

### Hypotonic and isotonic treatments

Isotonic solution (300 mOsm/L; 60 mM NaCl, 5 mM KCl, 2 mM MgCl₂, 2 mM CaCl₂, 10 mM HEPES, 10 mM glucose, and 160 mM D-mannitol) and hypotonic solution (140 mOsm/L; 60 mM NaCl, 5 mM KCl, 2 mM MgCl₂, 2 mM CaCl₂, 10 mM HEPES, and 10 mM glucose) were prepared, adjusted to pH 7.4, and filter sterilized ^56^. HEK293T/17 cells transfected with membrane tension indicator constructs or control plasmids were incubated overnight to allow indicator expression. The following day, cells were acclimated to isotonic conditions by replacing the culture medium with 400 μl isotonic solution for at least 30 min in the cell culture incubator. During imaging, 800 μl hypotonic solution was added to the isotonic solution to induce rapid cell swelling and membrane stretch. Because the FRET indicator showed a light dependent response, hypotonic solution was typically added after approximately 65% of the imaging period had elapsed to allow a stable baseline to be established.

### Fluorescence microscopy for live cell FRET recording

Fluorescence imaging was performed using a spinning-disk confocal microscope consisting of a Yokogawa CSU-W1 confocal scanner unit mounted on a Nikon Eclipse Ti2 inverted microscope and equipped with a Hamamatsu ORCA-Fusion BT sCMOS camera controlled by NIS-Elements AR software. During the early screening phase of the project, cells were imaged under a 40×, 1.15 numerical aperture water immersion objective (Nikon MRD77410). Three channels corresponding to CFP, CFP–YFP FRET, and YFP were acquired. Excitation was provided by 445 nm and 514 nm laser lines, directed to the sample through a 445/514/640 multi-band dichroic mirror, and emission was collected through a filter wheel carrying 472/30 nm (CFP) and 535/30 nm (YFP) bandpass filters. To minimize motion artifacts associated with cell volume changes, volumetric imaging was performed at 0.4 μm per z-step for each field. Images were acquired every 30 s for a total duration of 15 min.

To evaluate chemigenetic designs containing eGFP/Halotag7 labeled with JF585 dye, cells were imaged under a 60× oil-immersion objective (CFI60 Plan Apochromat Lambda D 60× Oil, MRD71670, Nikon). Epifluorescence filter sets purchased from Chroma were used as follows: 49002 ET-EGFP (FITC/Cy2), 49306 ET-Red #1 FISH/JF585, a custom GFP–JF585 FRET filter set (ET495/25x, 25mm in a ring T515lp, 25.5 x 36 x 1mm ET625/30m, 25mm in a ring, Chroma), 49307 ET-Far Red FISH/JF635, and a custom GFP–JF635 FRET filter set (ET495/25x, 25mm in a ring T515lp, 25.5 x 36 x 1mm ET667/30m, 25mm in a ring, Chroma) for green-to-red and green-to-far-red FRET imaging, respectively. With light exposure set to 5%, volumetric imaging was performed at 1.5 μm per z-step for a total of four z-steps. Images were acquired every 1 min for a total duration of 10–12 min.

### Optical tweezer measurements

Force measurements together with confocal FRET measurements (Excitation laser 488 nm and Emission filters 680/42 nm) were performed using a Lumicks C-Trap Dymo system. Cells were cultured on 30 mm × 22 mm coverslips (Corning) coated with Matrigel (Corning). Immediately before measurement, a simple chamber was constructed by inverting the coverslip onto a standard microscope slide using two strips of double-sided adhesive tape coated with a thin film of vacuum grease as spacers, yielding a chamber depth of approximately 100 μm. A total of 100 μl experimental buffer consisting of the medium to be tested (for example, FluoroBrite, hypotonic, or hypertonic solution), supplemented with concanavalin A coated beads (1 µm diameter) (approximately 1 × 10^6^ beads/ml) and an oxygen scavenger cocktail containing 21 mU/ml PCD (MP Biomedicals, 151975) and 2.5 mM PCA (MP Biomedicals, 156421), was introduced into the chamber. The chamber was then sealed with warm VALAP (a 1:1:1 mixture by weight of Vaseline, lanolin, and paraffin wax). The outer coverslip surface was rinsed with deionized water to prevent contamination of the microscope optics.

Optical trap stiffness was determined by fitting the power spectral density of trapped bead vibrations, and the trapping laser intensity was adjusted to achieve a trap stiffness of approximately 0.4-0.6 pN/nm. Trap stiffness calibration was performed once per cell sample at approximately 10 μm above the coverslip surface to minimize surface effects. Each sample was assayed for approximately 1 h at ∼25°C to reduce cell stress before measurement.

Cells expressing CAG-SurForce1 or G-rigid-H(L271E)-CAAX and labeled with JF635 dye were identified by confocal fluorescence imaging (488 nm excitation, 511 nm/20 nm donor emission filter, and 680 nm/42 nm acceptor emission filter; 0.1 ms pixel dwell time). A region of the plasma membrane was imaged for approximately 30 s to establish baseline FRET before a trapped bead was brought into contact with the membrane. The bead was allowed to interact with the membrane for several seconds and was then slowly retracted by approximately 3 μm. After tether formation was confirmed, the stage height and trapping laser focus were adjusted to bring the tether into optimal focus. The bead was then moved away from the cell in a series of 2 μm steps at a velocity of 2 μm/s, with approximately 10 s between steps, until the tether detached or the travel limit of the optical trap was reached. Cells were then observed for an additional 30 s to monitor relaxation of the FRET signal. The force curve obtained during the initial approach was used as a baseline correction for the subsequent tether pulling force curve recorded during tether pulling.

### Concanavalin A coated bead preparation

A total of 100 μl carboxylated polystyrene beads (100 mg/ml) was briefly vortexed and added to 900 μl activation buffer (10 mM MES, 100 mM NaCl, pH 6.0). Beads were centrifuged three times (5 min at 5000 rcf at 4°C), and after each spin the supernatant was discarded and replaced with a fresh activation buffer. Beads were sonicated for 10 s to minimize aggregation. EDAC [1-(3-dimethylaminopropyl)-3-ethylcarbodiimide hydrochloride; Fisher Scientific, AAA1080703; 5 mg] and NHSS (N-hydroxysulfosuccinimide; Fisher Scientific, H1304200MG; 10 mg) were combined, and the beads were added to this mixture and incubated for 30 min at room temperature with gentle rocking. Subsequently, 1.4 μl β-mercaptoethanol (BME; Sigma, M6250) was added to quench the EDAC reaction, and the mixture was gently mixed for 30 s.

Beads were centrifuged three times, each time discarding the supernatant and resuspending the pellet in a coupling buffer (100 mM phosphate buffer, pH 7.4). After the final spin, the beads were resuspended in a 250 μl of coupling buffer. In a separate tube, 55 μl BSA (100 mg/ml) was combined with 75 μl concanavalin A (4 mg/ml; Sigma, C2010) and mixed thoroughly. The beads were then added to this protein mixture, gently mixed by aspiration, and incubated overnight at 4°C with gentle shaking. The following day, beads were centrifuged twice, resuspended in 1 ml PBS after each spin, and then spun once more and resuspended in quenching solution (30 mM hydroxylamine; Sigma, 159417). After incubation for 30 min at room temperature, the beads were centrifuged twice, each time resuspended in 1 ml PBS. After a final spin, the beads were resuspended in 100 μl PBS, supplemented with 0.5 μl BSA (100 mg/ml), and stored at 4°C.

### Fabrication and functionalization of micropillar arrays

The workflow consisted of three major steps: fabrication of the micropillar array, functionalization of the PDMS micropillar array to enable cell attachment selectively on the post-top surfaces, and fabrication of negative control arrays with zero height micropillars.

### Fabrication of PDMS micropillar arrays

PDMS micropillar array membranes were fabricated as previously described ^57^. Briefly, negative molds of PDMS micropillar arrays were prepared by mixing poly(dimethylsiloxane) (PDMS; Sylgard 184, Dow Corning, Midland, MI) at a 1:10 (w/w) curing agent-to-base ratio. The PDMS prepolymer was degassed, poured over a silicon micropillar array master, and baked at 110°C for 20 min. After curing, the PDMS was peeled from the silicon master and oxidized by air plasma treatment (Plasma Prep II, West Chester, PA) for 1 min. The resulting negative PDMS mold was silanized overnight under vacuum using vapor of (tridecafluoro-1,1,2,2-tetrahydrooctyl)-1-trichlorosilane (United Chemical Technologies, Bristol, PA).

To generate the final micropillar array, PDMS prepolymer was poured over the silanized negative PDMS template, degassed under vacuum, and brought into direct contact with a PDMS-coated coverslip. Arrays were cured at 110°C for 20 h and then carefully peeled off. Collapsed PDMS micropillars, which were occasionally observed during peeling, were recovered by sonication in 100% ethanol for 30 s to 1 min, followed by dry release using liquid CO₂ in a critical point dryer (Samdri-PVT-3D, Tousimis).

### Functionalization of PDMS micropillar arrays

Functionalization was performed by microcontact printing as previously described ^58^. Flat, featureless PDMS stamps were fabricated and incubated overnight at 4°C in fibronectin solution (10 μg/ml; Cytoskeleton Inc). The stamps were then rinsed thoroughly with deionized water and dried under nitrogen. Protein-coated PDMS stamps were brought into conformal contact with PDMS micropillar arrays that had been pretreated with ultraviolet/ozone (UVO-CLEANER, Jelight), thereby transferring adhesive proteins selectively to the tops of the micropillars.

### Negative control arrays (zero height micropillars)

For the negative control, circular fibronectin patterns were printed directly onto flat PDMS substrates using a microcontact stamp-off method ^59^. Briefly, 1:10 PDMS prepolymer was spin-coated onto glass coverslips and baked at 60°C for 24 h. The surface was then incubated overnight at 4°C with fibronectin 10 μg/ml in MEM solution (Cytoskeleton Inc), rinsed with distilled water, and dried under nitrogen immediately before stamping. In parallel, a 1:10 PDMS negative mold was cast against the silicon master and treated with UV ozone for 7 min. The negative PDMS mold was then placed in conformal contact with the fibronectin coated flat PDMS substrate to remove fibronectin from the areas directly underneath the mold, thereby patterning the surface.

### Animals

All experiments were performed in accordance with the University of Michigan Institute of Animal Care and Use Committee requirements and Unit for Laboratory Animal Medicine guidelines. For neuron cultures, timed-pregnant Swiss Webster mice were purchased from Taconic Biosciences and housed in the University of Michigan animal facility for three to five days before delivery. Neonatal pups (postnatal day 1-3) of both sexes were used to prepare primary neuronal cultures. For embryonic day (E)15.5 colon tissues, C57BL/6 mice were used for timed pregnancies, with the day that a vaginal plug was observed being designated as E0.5. Dissection was performed according to an established protocol ^60^.

### Primary neuron cultures

Cultured hippocampal neurons were prepared from neonatal (postnatal day 1 to 3) Swiss Webster mice (Taconic) as previously described ^61, 62^. Briefly, the brains of ice-anesthetized neonatal mice were decapitated, and the brains were dissected and placed in ice-cold dissection buffer (1 mM kynurenic acid, 10 mM MgCl₂, 35 mM D-glucose in HBSS). Subsequently, hippocampal tissue was isolated from the brains and treated with papain for 10 min at 37°C, followed by a 5-minute ovomucoid inhibition. The dissociated tissues were triturated, and a single-cell suspension was prepared using neuronal culture media (MEM with 10 mM HEPES, pH 7.4, 10% fetal bovine serum, 2% B27 supplement, 2 mM L-glutamine, 1 µM transferrin, 25 mM D-glucose). Cells were seeded at a density of 40,000 cells per 100 µL on Matrigel (Corning)-coated glass-bottom 24-well plates or coverslips (Carolina) and then incubated in a humidified cell culture incubator at 37°C with 5% CO₂. After the cells had settled and attached to the glass, 1 mL of neuronal culture media was added. When glial or supportive cells reached approximately 80% confluency (usually two days after plating), 1 mL neuronal culture media supplemented with 4 µM AraC was added to each well, resulting in a 2 µM AraC final concentration.

Cultured neurons were transfected at DIV7 with either CAG-SurForce, UbC-SurForce, GH(L271E)-CAAX or G-rigid-H(L271E)-CAAX DNA construct as indicated in the graphs by using calcium phosphate reagents from an Invitrogen kit. Transfection procedures were described previously ^63^. In this study, mixtures of 500 ng of the indicated construct of interest with 1000 ng pUC19 plasmid were allocated to each well in a 24-well culture plate.

### Immunofluorescent staining

Neuronal cultures were fixed in 4% paraformaldehyde (Electron microscopy sciences) under cold condition for 30 min. After cells were washed 3 to 5 times with PBS, cells were washed in PBS containing 0.1% Triton X-100. Blocking buffer (1% BSA, 1% FBS and 0.1% Triton X-100 in PBS) was added to the culture and kept at room temperature for 30 minutes. Cells were then incubated with primary antibody Neurofascin 186 (D6G6O) Rabbit Monoclonal Antibody (Cell Signaling Technology) for 1 h at room temperature or overnight under cold condition. Subsequently, cells were washed in PBS containing 0.1% Triton X-100 at room temperature before incubation in the dark with goat anti-rabbit IgG (H+L) highly cross-adsorbed Alexa Fluor™ 647 secondary antibody (Invitrogen) incubation in dark. Cells were then washed three times with PBS containing 0.1% Triton X-100 for 5 min each at room temperature. The fluorescent signals were recorded to match the live cell imaging visual fields for axon identification.

### Electrophysiological measurements

HEK293T/17 cells were transfected with a construct of interest as indicated in the graphs. During recordings, cultured cells were perfused with room temperature isotonic ringer solution containing: 70 mM NaCl, 130 mM sucrose, 5 mM KCl, 2 mM CaCl₂, 2 mM MgCl₂, 10 mM HEPES, pH adjusted to 7.4 with NaOH, osmolality = 302–310 mOsm. Cultured neurons were transfected at DIV7 with constructs of interest as indicated in the graphs by using calcium phosphate reagents from an Invitrogen kit. During recordings, neuron cultures (at DIV15 to DIV20 in different batches of replicate experiments) were perfused with room temperature artificial cerebrospinal fluid containing: 70 mM NaCl, 110 mM sucrose, 30 mM glucose, 5 mM KCl, 2 mM CaCl₂, 2 mM MgCl₂, 10 mM HEPES, pH adjusted to 7.4 with NaOH, osmolality = 299-312 mOsm.

Recording pipettes and puffer pipettes were pulled on a P-1000 microelectrode puller (Sutter Instrument) from borosilicate glass capillaries (outer diameter = 1.5 mm, inner diameter = 0.86 mm). Pipette resistances ranged from 4–8 MΩ. Recording pipettes were filled with an internal solution containing: 115 mM K-gluconate, 7.73 mM KCl, 0.5 mM EGTA, 10 mM HEPES, 10 mM Na₂-phosphocreatine, 4 mM MgATP, 0.3 mM NaGTP, and 0.1% biocytin (w/v), pH adjusted to 7.3 with KOH, osmolality = 290 mOsm.

All recordings were made with a Double Integrated Patch Clamp Amplifier (Double IPA, Sutter Instrument). Data were sampled at 50 kHz and low-pass filtered at 10 kHz, and acquisition and analyses were performed using SutterPatch software (Sutter Instrument). Recordings with series resistance >20 MΩ were discarded. All reported membrane potentials are corrected for an 11 mV liquid junction potential.

Cells were visualized using a Nikon FN1 microscope equipped with Dodt gradient contrast imaging, a 0.8 NA 40X water-immersion objective, epifluorescence imaging, and a Retiga Electro CCD camera (Teledyne).

In the current clamp, the following intrinsic physiological parameters were assessed: resting membrane potential and membrane time constant (Tau), assessed using current steps that elicited 2–5 mV hyperpolarization from rest. Series resistance and pipette capacitance were corrected using bridge balance.

In the voltage clamp, 10 mV voltage steps ranging from −90 mV to +40 mV were delivered and averaged over multiple trials. Holding current at −90 mV was determined prior to voltage steps. Input resistance was determined by measuring the slope of a line fit to the voltage vs. current relationship for voltage steps ranging from −90 mV to −60 mV. Whole-cell capacitance and electrode series resistance were compensated. Membrane tension indicator function was measured using a pipette attached to a pressure ejection system based on an OpenSpritzer design ^64^. Puffer pipettes were filled with a hypotonic ringer solution containing: 70 mM NaCl, 5 mM KCl, 2 mM CaCl₂, 2 mM MgCl₂, 10 mM HEPES, pH adjusted to 7.4 with NaOH, osmolality = 155–172 mOsm. The puffer pipette was lowered and placed at a reference distance from the HEK cell, the cell was held at −40 mV, and hypotonic ringer solution was released at 10 or 15 PSI; (circles and diamonds, respectively) for 100 ms to elicit membrane stretch. The resulting change in current was measured for 2 seconds following the puff and averaged across multiple trials. Changes in current were determined by subtracting baseline trials from experimental trials and averaging current over a 500 ms period following the puff.

### Embryonic colon explant, AAV transduction, and imaging

The colon was dissected from E15.5 mouse embryos and opened longitudinally to expose the epithelial surface. UbC-SurForce1 packaged in AAV2 was added to tissues at a titer of 1x10^11^ vg/mL in DMEM supplemented with 20% fetal bovine serum (FBS) for 24 h at 37°C in a humidified atmosphere containing 5% CO₂ with gentle shaking, followed by an additional 24 h of culture in fresh medium. To label SurForce1, JF585-HaloTag was subsequently added to the culture medium to final concentration at 500 nM and incubated for 5 h.

For imaging, the tissue was mounted on a membrane filter (Sigma #PICM03050) with the apical side facing down and positioned in a 6-well glass-bottom plate. The imaging medium contained 20 µM nifedipine to inhibit smooth muscle contraction. 3D timelapse imaging was performed using a Nikon AX R confocal microscope with an APO LWD 20x water immersion objective for 10 h at 30-min intervals, covering a depth of 200 µm with a z-step size of 3.5 or 5 µm. EGFP signal was detected by excitation via a 488 nm laser and an emission range 499 nm - 551 nm. FRET signal was detected using donor excitation with the 488 nm laser and an emission range of 597-750 nm.

### Statistical analysis and reproducibility

Statistical analysis was performed in Prism (GraphPad). All statistical tests were two-sided.

## Acknowledgement

We thank Jacob Wong and Derek Zhang for technical assistance. We thank Siranush Babakhanova, Lacramioara Bintu, Allen P. Liu, Pedro R. Lowenstein, Gary D. Luker, Kathryn E. Luker, Marlene Rabinovitch, Kristy Red-Horse, Nikki Rodgers, Nelson Spruston, and Sean M. Wu for discussion. We thank University of Michigan LSA Biophysics Single Molecule Analysis in Real-Time Center Core Facility.

## Funding Statement

J.D.H. discloses support for the research of this work from the National Science Foundation (NSF) (MRI-R2ID award grant number DBI-0959823) and the National Institutes of Health (NIH) (grant number 1S10OD034294-01A1 to Nils G. Walter). T.R.H. is supported by the MCDB departmental startup fund from the University of Michigan (U-M). J.F. is supported by the National Science Foundation (CMMI 2325361, CMMI 2517721). M.T.R. is supported by NIH grants F31 DC023101 (EDMH) and R01 DC018284 (MTR). C.L. is supported by the National Institutes of Health (NIH) Director’s New Innovator Award (DP2MH140133), the NIH/NINDS (R01NS144823), the Glenn Foundation for Medical Research and American Federation for Aging Research Grant Award for Junior Faculty, the Klingenstein Fellowship Award in Neuroscience, and the Research Scouts Program at the U-M Medical School.

## Author contributions

J.L. and C.L. conceived the concept of SurForce and made high-level plans for this project. J.L. designed molecular constructs, performed cell culture experiments and associated data analysis, with input from C.L. E.D.M.H. performed electrophysiology in HEK cells under hypotonic stimulation and in neurons, and M.T.R. interpreted the electrophysiology results. R.Y. and T.R.H. performed the mouse embryonic colon tissue experiments. Z.X. and J.F. fabricated the micropillars. J.L. and J.D.H. performed the optical tweezer experiments. Y.Q. and C.L. performed the initial assessment of the eGFP–HaloTag7 FRET pair. R.E.C. provided input on FRET characterization experiments in cell culture. P.L. and D.W. performed FRET ratio image processing. L.Z. performed protein structure analysis of indicator designs. D.S. established the confocal and epifluorescence imaging procedures. Y.W. performed the pH stability experiment. Y.Y. performed neuron transfection. A.L. and A.D. developed the CNN+LSTM computational model. J.L. and C.L. wrote the manuscript with input from E.D.M.H., R.Y., Z.X., J.D.H., L.Z., J.F., T.R.H. and M.T.R., C.L. supervised the project.

## Conflict of interest

J.L. and C.L. declare that they applied for a provisional patent application (64/217,737) based on the work presented in this paper.

## Use of generative AI in manuscript preparation

During the preparation of this manuscript, the authors used Claude Opus 5 (Anthropic) to assist with word choice in author-written text. After using this tool, the authors thoroughly reviewed, edited, and verified all text and took full responsibility for the content of the published work.

## Sequence and material availability

The sequences of SurForce are available in Table 2. The plasmids of SurForce will be available at Addgene upon completion of the deposition process; pAAV-CAG-SurForce0.5 (Addgene ID 266855), pAAV-CAG-SurForce1 (Addgene ID 266856), pAAV-UbC-SurForce1 (Addgene ID 266857), pAAV-CAG-GH-CAAX (Addgene ID 266858), pAAV-CAG-G-rigid-H-CAAX (Addgene ID 266859).

## Supplementary materials

Supplementary Fig. 1 to 17

Supplementary Table 1 and 2

Supplementary Videos 1 to 4

**Supplementary Fig. 1:**
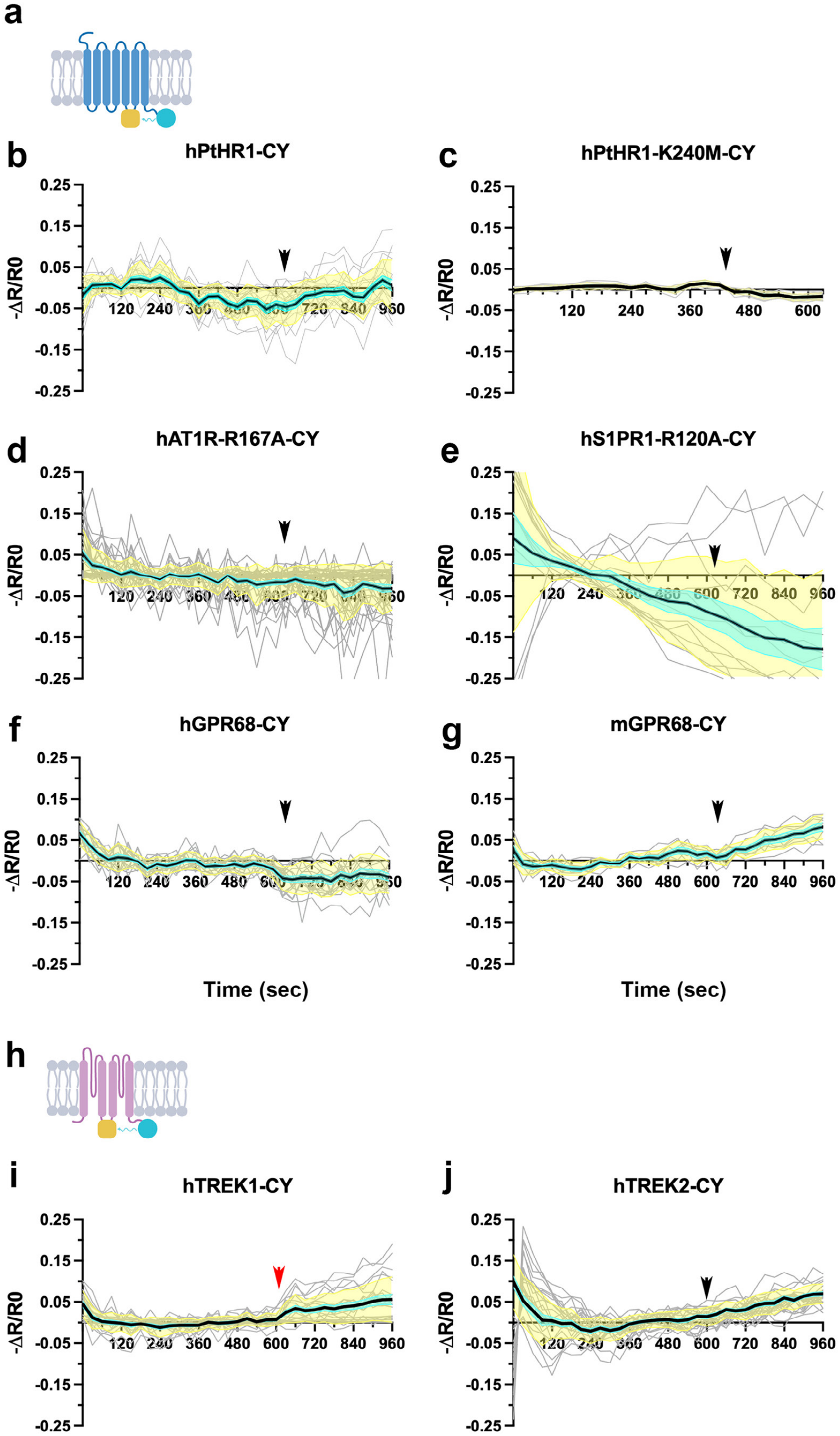
Initial screening of the membrane tension indicator using cyan-yellow (CY) FRET pair across candidate GPCR and tandem pore domain potassium channel (K2P) backbones. **a,** Schematic of the GPCR based CY FRET indicator design. A seven-transmembrane G-protein-coupled receptor (blue) is C-terminally tagged with a cyan donor (teal) and yellow acceptor (yellow), reporting conformational/positional change as the normalized change in FRET ratio (−ΔR/R0). **b–g,** −ΔR/R0 over time for each GPCR backbone in response to hypotonic stimulation (applied at the arrow, after 10 minutes in most cases): (b) hPtHR1-CY (n = 19), (c) hPtHR1-K240M-CY (n = 8), (d) hAT1R-R167A-CY (n = 40), (e) hS1PR1-R120A-CY (n = 13), (f) hGPR68-CY (n = 18), and (g) mGPR68-CY (n = 8). The K240M, R167A, and R120A point mutations abolish the receptors’ native chemical (ligand evoked) responses, isolating any membrane tension dependent signal. Gray traces, individual cells; dark trace, mean; cyan band, SEM; yellow band, SD. **h,** Schematic of the K2P based CY FRET indicator design. A K2P (lavender) is C-terminally tagged with the same cyan donor and carries a yellow acceptor inserted into an intracellular loop. **i, j,** −ΔR/R0 over time for the K2P backbones in response to hypotonic stimulation: (**i**) hTREK1-CY (n = 21) and (**j**) hTREK2-CY (n = 23). Arrows mark the stimulation: a red arrow (**i**) denotes a construct showing a hint of a response to hypotonic stimulation, whereas a black arrow denotes constructs with little or no apparent response. Gray traces, individual cells; dark trace, mean; cyan band, SEM; yellow band, SD. Across all backbones tested, the CY pair produced small and variable −ΔR/R0 responses to hypotonic stimulation, motivating the switch to the eGFP-HaloTag (JF585 or JF635 dye) FRET pair used in the final SurForce indicator.

**Supplementary Fig. 2:**
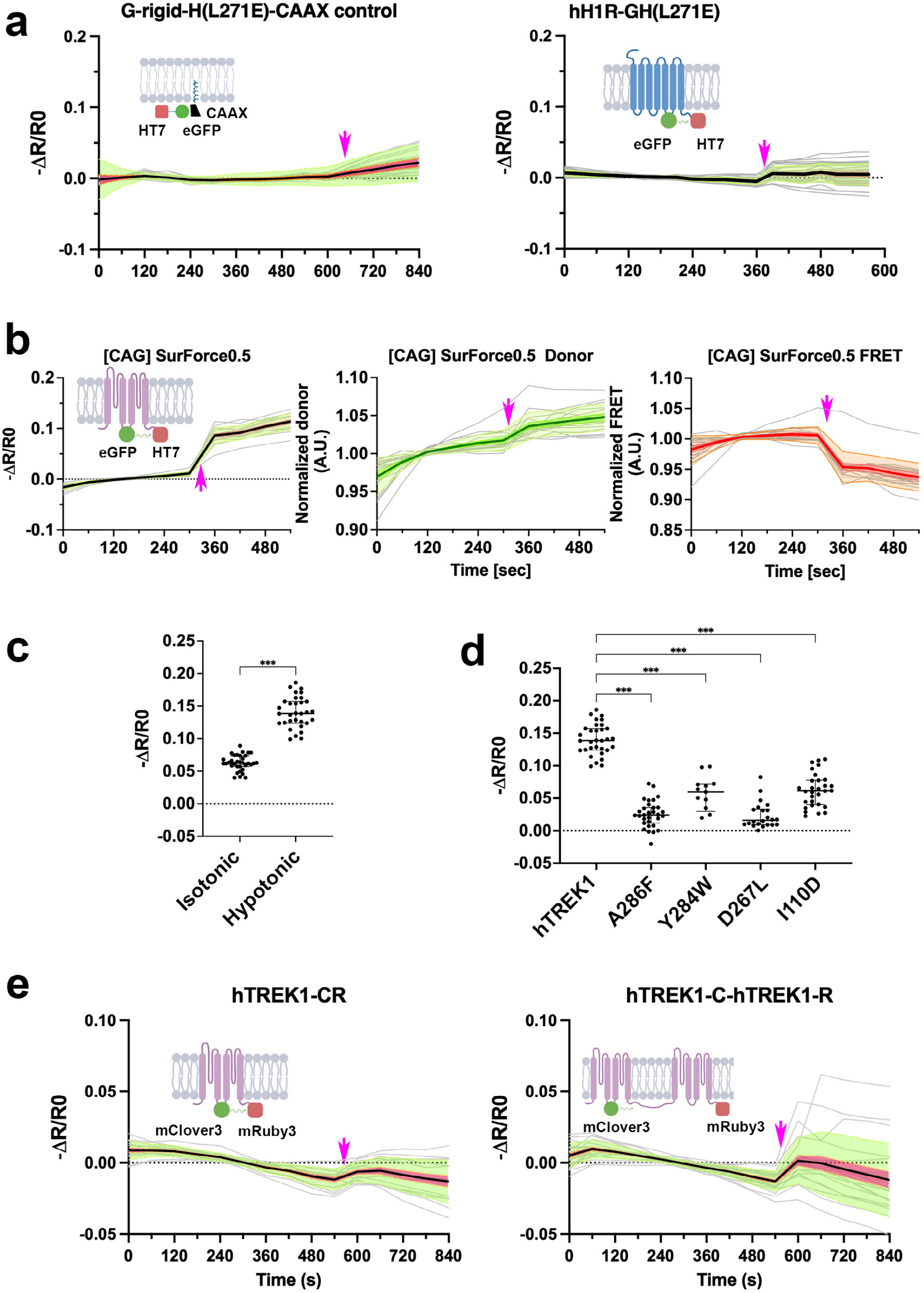
Time course FRET imaging of the GH(L271E) constructs. **a,** −ΔR/R0 over time in response to hypotonic stimulation (applied at the magenta arrow) for the negative controls screened in Figure 1d: the membrane-anchored GH(L271E)-CAAX control (n = 20) and hH1R-GH(L271E) (n = 28). Insets show the corresponding eGFP donor / HaloTag7 (HT7) domain arrangement for each backbone. Gray traces, individual cells; black trace, mean; green band, SD; red band, SEM. **b,** Epifluorescence imaging of SurForce0.5. Reducing the z-stacks to 4 slices stabilizes the baseline before hypotonic stimulation. Data records of the CAG-SurForce0.5 response in its ratiometric and single-channel components. Left, FRET ratio (−ΔR/R0); middle, normalized donor (eGFP) intensity, which rises after stimulation; right, normalized FRET/acceptor intensity, which drops thus confirming that the −ΔR/R0 change reflects a genuine, anti-correlated FRET change rather than an imaging artifact. Magenta arrow marks stimulation. Curves were NOT baseline corrected. Gray traces, individual cells; bold trace, mean; shaded bands, SD (outer) and SEM (inner). n = 16 cells. **c,** Summary of the endpoint −ΔR/R0 for hTREK1-GH under isotonic (n = 33) versus hypotonic (n = 31) conditions. The hypotonic response was significantly larger. Each point is one cell; horizontal bars, median ± interquartile; ***p < 0.001, Welch’s test. **d,** Summary of endpoint −ΔR/R0 under hypotonic stimulation for wild-type hTREK1-GH (n = 33; same data as in Supplementary Fig. 2c) versus the A286F (n = 31), Y284W (n = 13), D267L (n = 32), and I110D (n = 30) mutants. Each mutation significantly reduced the response relative to wild-type, confirming that the indicator signal depends on hTREK1 mechanogating. Each point is one cell; horizontal bars, median ± interquartile; ***p < 0.001, Kruskal-Wallis’s test. **e,** −ΔR/R0 over time for an alternative FRET pair, mClover3 (donor, “C”) and mRuby3 (acceptor, “R”). hTREK1-CR (n = 13), with both fluorophores on a monomer, and hTREK1-C–hTREK1-R (n =19), with the donor and acceptor split across the tandem-linked hTREK1 dimer. Both configurations produced only small −ΔR/R0 responses to hypotonic stimulation (magenta arrow), supporting the choice of the eGFP-HaloTag7(L271E) pair for the final SurForce indicator. Curves were baseline corrected. Gray traces, individual cells; black trace, mean; green band, SD; red band, SEM.

**Supplementary Fig. 3:**
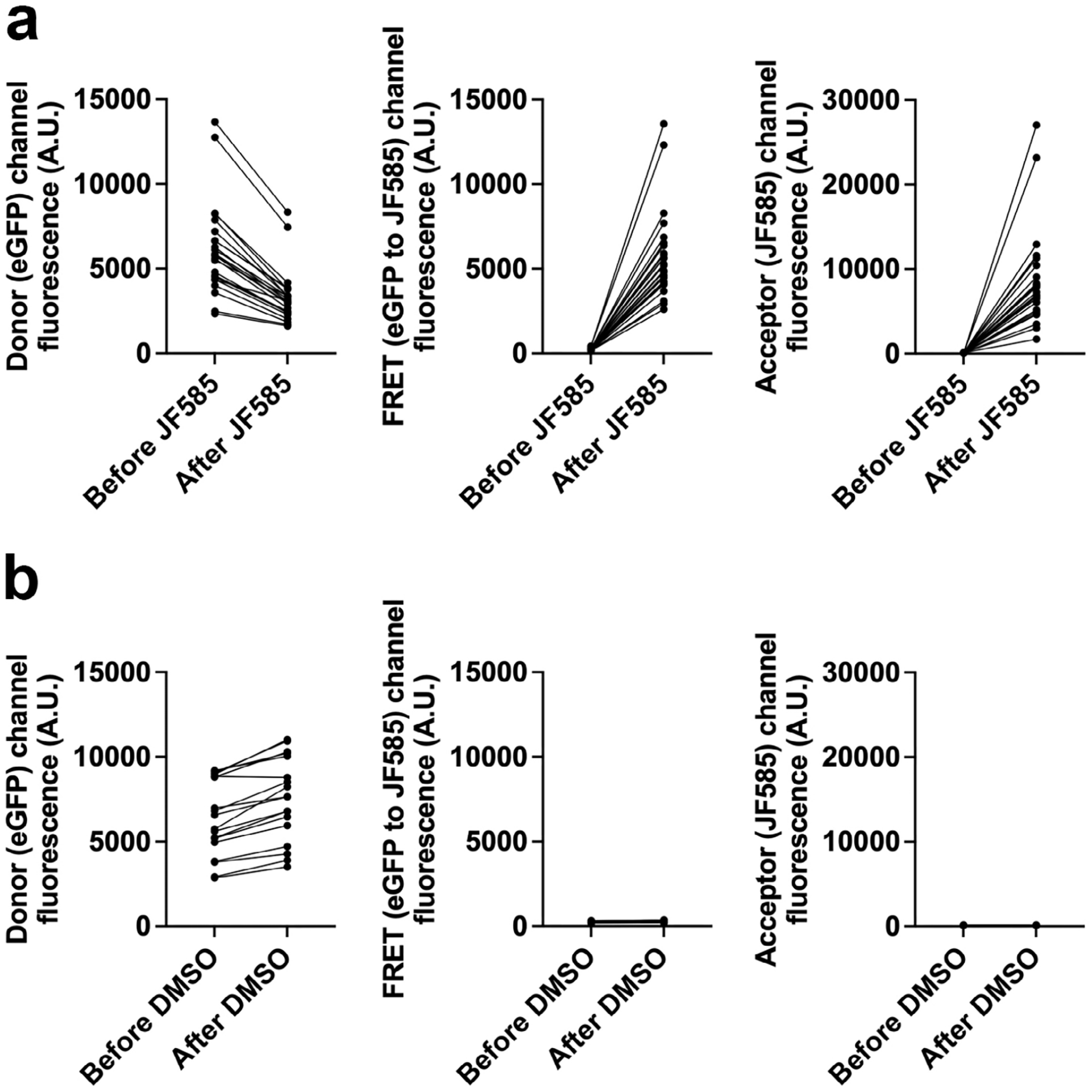
HaloTag labeling with JF585, but not the DMSO vehicle, decreases eGFP fluorescence, supporting donor-acceptor FRET pair. **a,** Effect of adding the HaloTag ligand JF585 to CAG-SurForce expressing cells, shown as paired before/after measurements for three channels: donor GFP signal (left), sensitized FRET emission (middle), and directly excited acceptor emission (right). After JF585 addition, donor fluorescence decreases while the FRET and acceptor signals rise from near zero, consistent with successful HaloTag labeling and the establishment of donor to acceptor energy transfer. Each line is one cell. Wilcoxon test, ***p < 0.001. n = 24 cells. Panel **a** (left and middle) here are the same data from Fig. 1e, plotted here for comparison. **b,** Vehicle control. Adding an equivalent volume of DMSO (the JF585 solvent) to CAG-SurForce1 expressing cells, shown as paired before/after for three channels. Each line is one cell. n = 18 cells. Together, these data show that the FRET and acceptor signals arise specifically from HaloTag7 labeling with JF585 rather than from the solvent.

**Supplementary Fig. 4:**
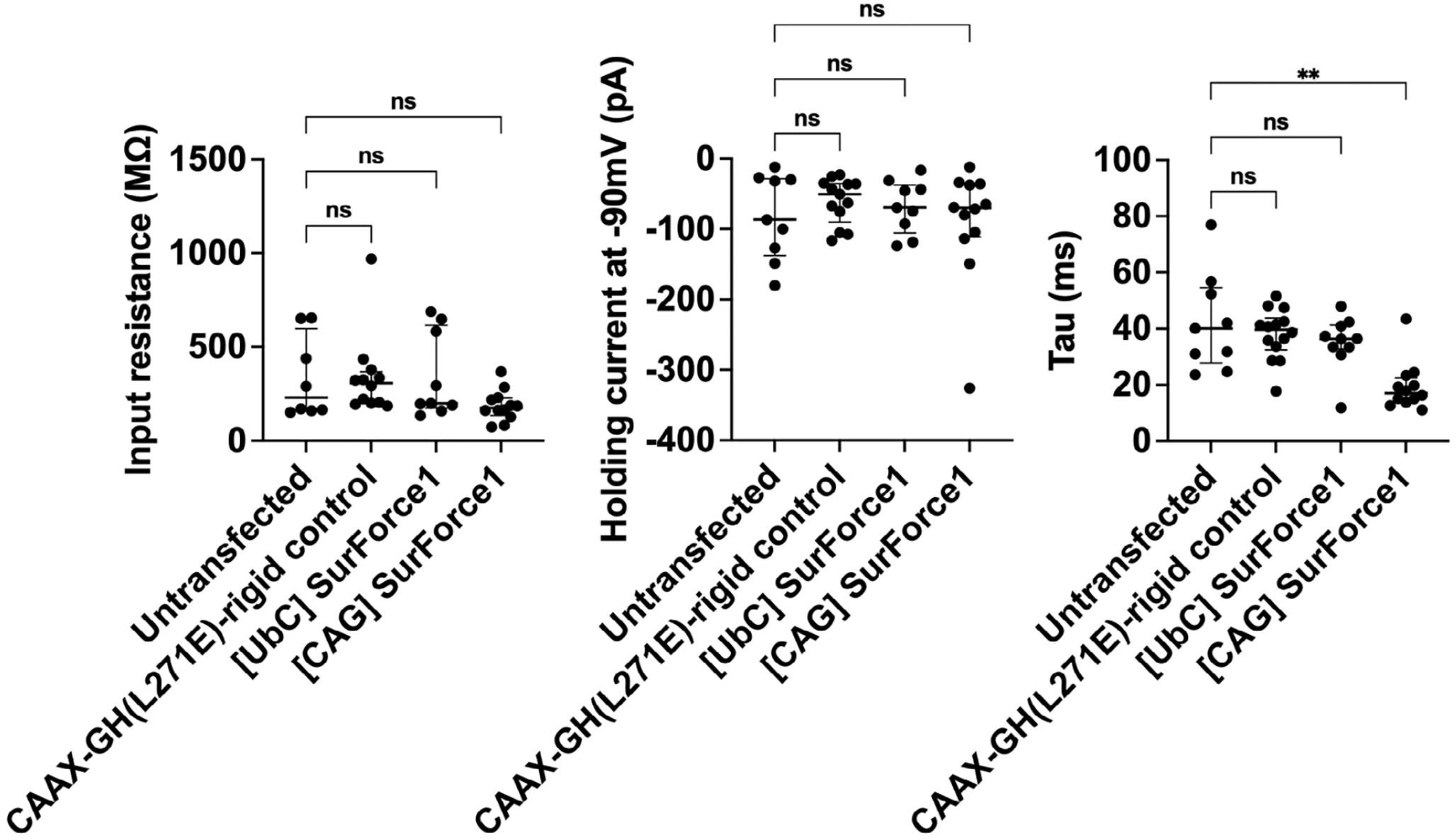
SurForce1 expression under the UbC promoter does not alter the membrane physiology in neurons while expression under the CAG promoter causes a reduction of Tau. Whole-cell patch-clamp measurements from cultured hippocampal neurons that were untransfected (n = 8) or expressing G-rigid-H(L271E)-CAAX (n = 14), UbC-SurForce1 (n = 10), or CAG-SurForce1 (n = 12). Three passive membrane properties are shown (left to right): input resistance (MΩ), holding current at −90 mV (pA), and the membrane time constant (ms). Input resistance and holding current did not differ significantly among the groups. Tau was also unchanged in the G-rigid-H(L271E)-CAAX (n = 14) and UbC-SurForce1 (n = 10) groups relative to untransfected (n = 9) neurons; only the strong overexpression CAG-SurForce1 (n = 12) construct showed a modest hyperpolarization of the resting potential and a reduction in Tau. Together, these data indicate that SurForce1 expression, particularly the UbC-driven levels used for imaging, does not meaningfully perturb neuronal membrane physiology. Each point is one neuron; horizontal bars, median ± interquartile; Kruskal-Wallis’s test; ns, not significant; *p < 0.05; **p < 0.02. n = 8-14 neurons per group.

**Supplementary Fig. 5:**
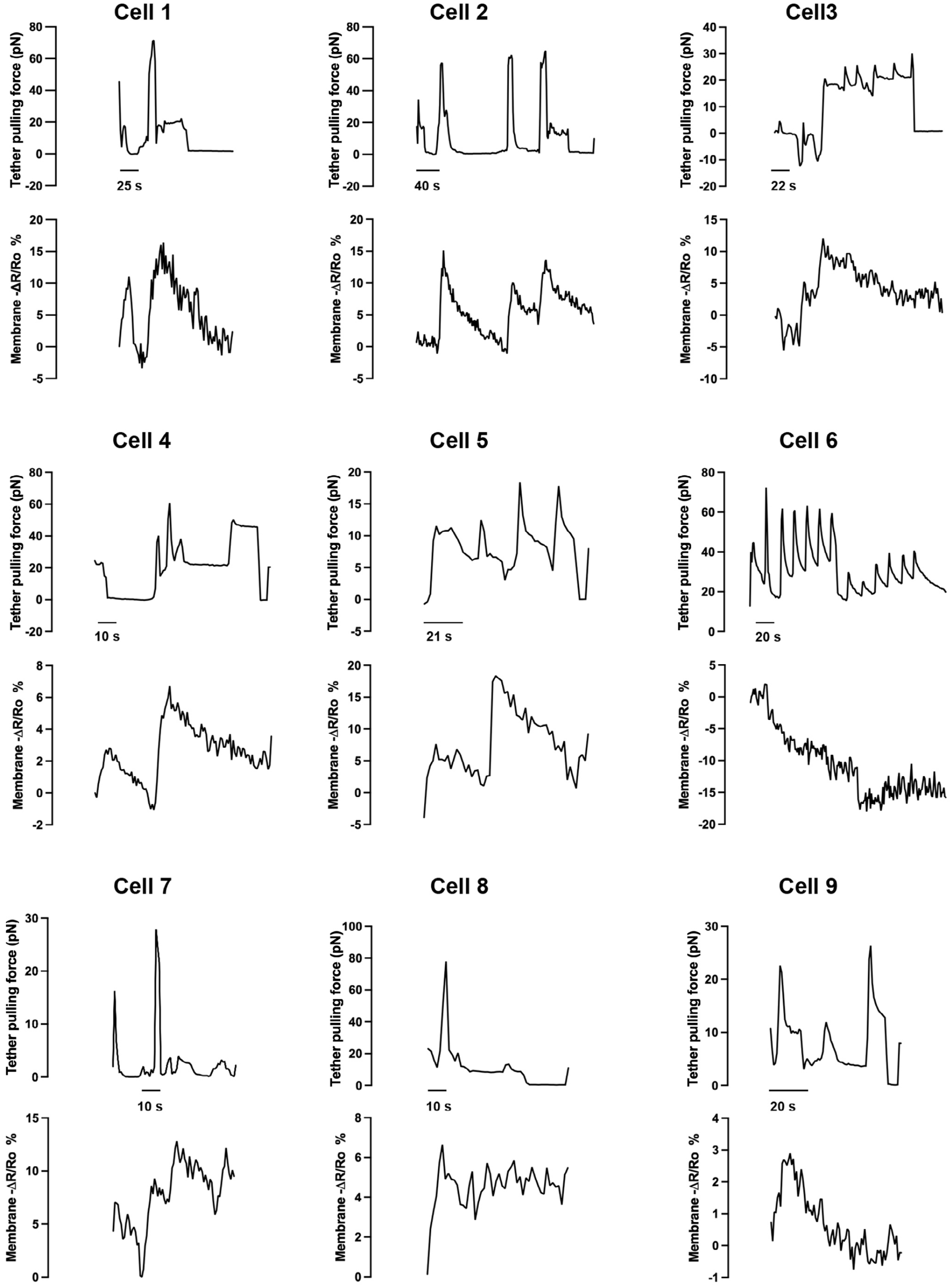
Representative single-cell raw traces relating optical-tweezer generated tether pulling force to the CAG-SurForce1 FRET ratio response. For each of six representative cells, two signals recorded simultaneously during optical tweezer membrane tether pulling are shown as a vertical stack: tether pulling force (pN, top), and SurForce1 response at the membrane (membrane −ΔR/R0, %, bottom). In each cell, increases and fluctuations in the tether pulling force are followed by concurrent increases in −ΔR/R0 at the membrane, illustrating the single-cell recordings that underlie the tether pulling force to FRET ratio change correlations quantified in Fig. 2f. Y-axis scales differ between cells to accommodate the range of each recording.

**Supplementary Fig. 6:**
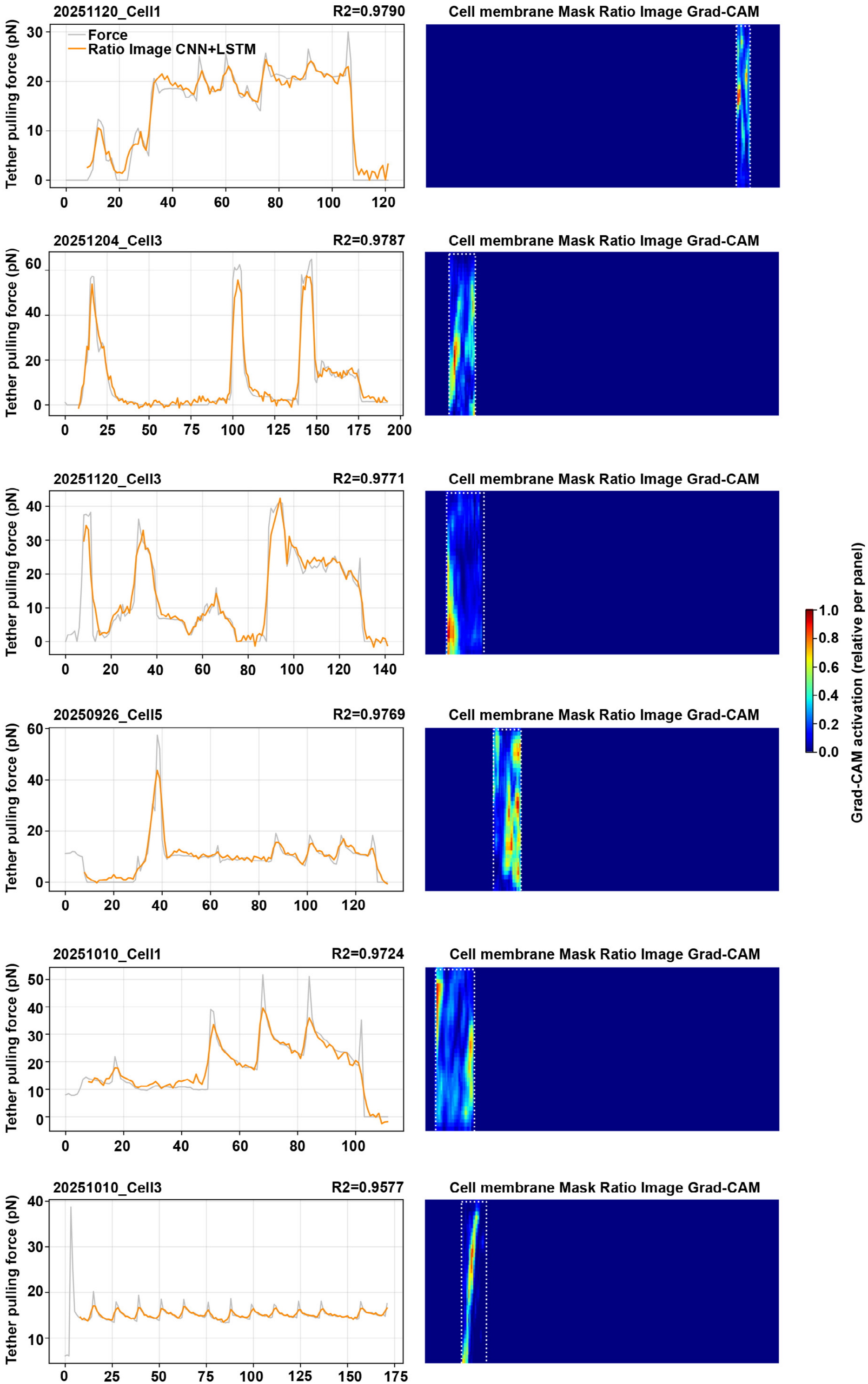
CNN+LSTM of FRET ratio within the cell-membrane region predicts the tether pulling force induced by optical tweezers. Raw measured tether pulling force traces (gray), CNN+LSTM predictions (orange), and spatial attribution method (Grad-CAM) maps for the FRET/donor ratio image. Dotted boundaries indicate the cell membrane region. Grad-CAM maps were normalized separately from 0 to 1; warmer colors denote greater positive relevance to the model’s spatial attribution. Grad-CAM characterizes only the CNN feature extractor.

**Supplementary Fig. 7:**
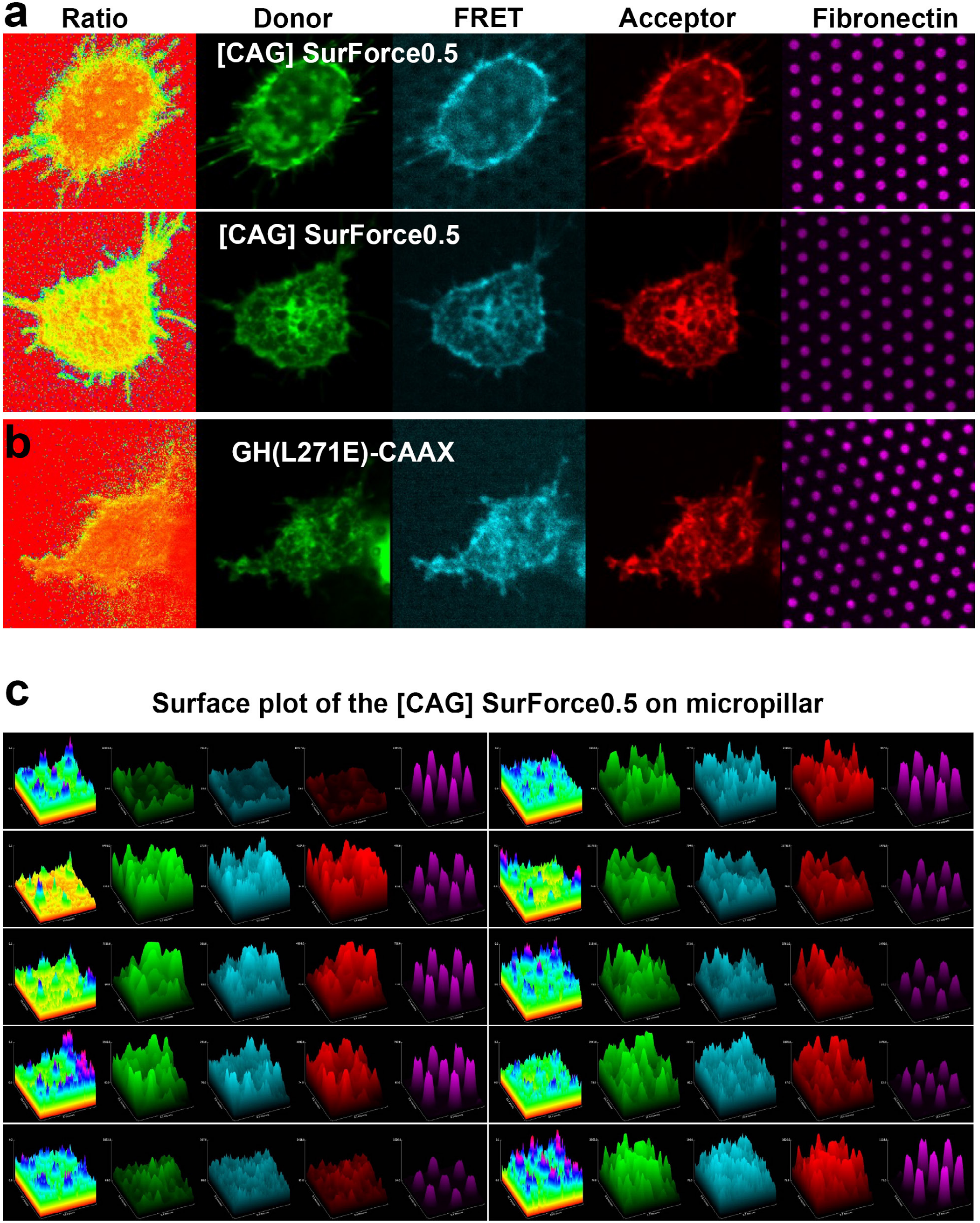
The monomeric CAG-SurForce0.5 /hTREK1-GH(L271E) also reports the static force of micropillar substrates. **a,** Representative confocal images of two CAG-SurForce0.5 expressing cells seeded on fibronectin-coated micropillars, shown across five channels (left to right): FRET ratio (pseudocolor), donor (green), FRET (cyan), acceptor (red), and fibronectin (magenta, marking the pillar tops). The two sets of images were recorded at different z-levels. The lower panel was acquired at a z-plane passing through the micropillar tips, producing visible hollows in the micrographs. At both z-levels, the FRET ratio heat maps showed less membrane tension on top of the micropillar, suggesting the membrane was more relaxed when supported by the pillar and more tense when it was suspended without support. **b,** The same five-channel imaging for the membrane anchored control GH(L271E)-CAAX on micropillars, which lacks the membrane tension sensing backbone. **c,** Surface (3D intensity) plots of hTREK1-GH-L271E on micropillars for multiple cells. For each cell, the five surface plots correspond, in order, to the FRET ratio, donor, FRET, acceptor, and fibronectin channels. The FRET-ratio peaks spatially coincide with the fibronectin (pillar-top) peaks, showing that CAG-SurForce0.5 reports the periodic static force imposed by the micropillar array, consistent with the CAG-SurForce1 data in Fig. 3.

**Supplementary Fig. 8:**
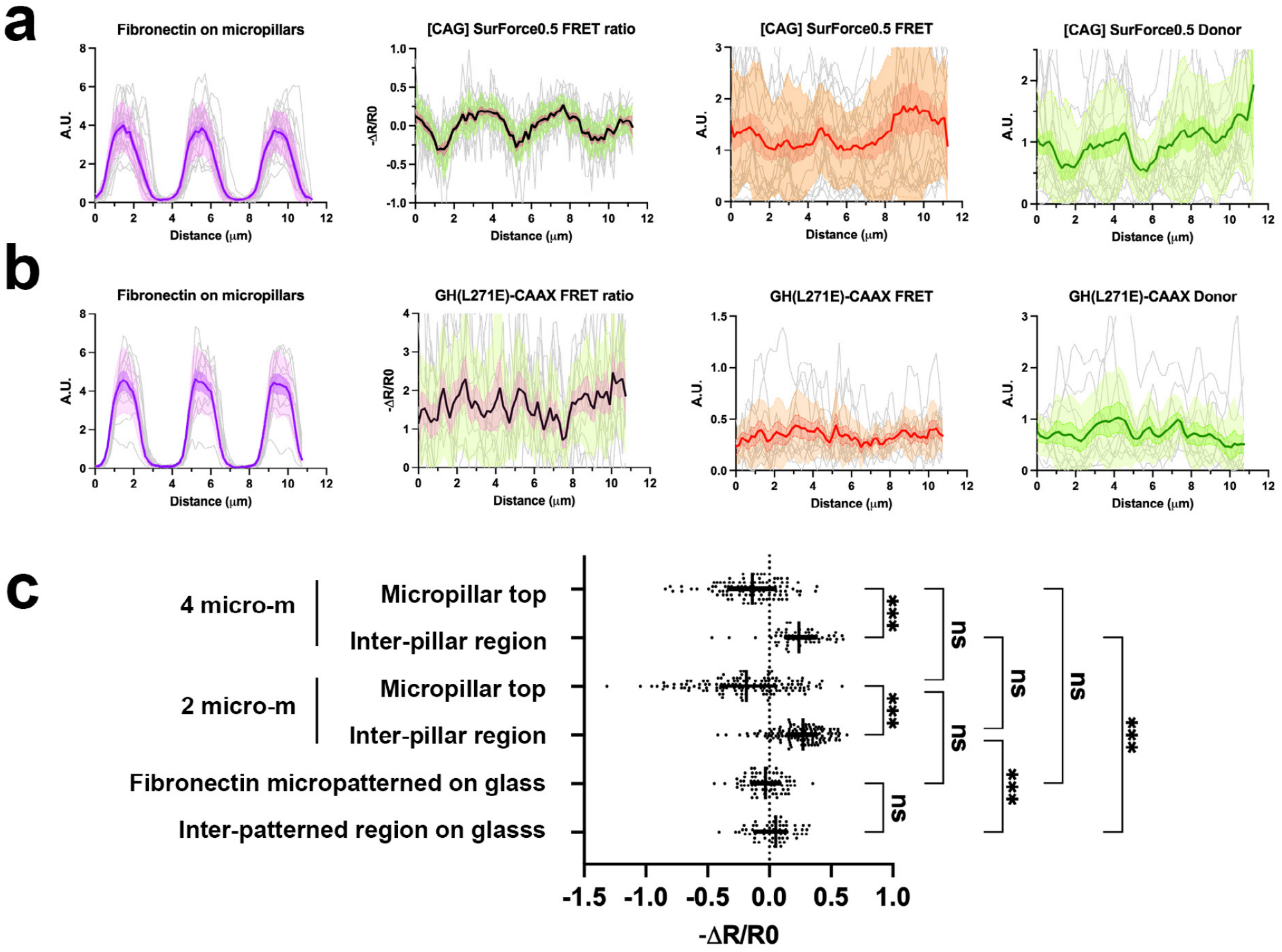
Quantification of the CAG-SurForce0.5 indicator on micropillar substrates. **a,** Line-scan profiles across the micropillar array (over ∼12 µm) for CAG-SurForce0.5: fibronectin on micropillars (left, periodic peaks marking the pillar tops), FRET ratio, FRET, and donor. The FRET-ratio peaks are periodic and coincide with the fibronectin (pillar-top) peaks, indicating lower membrane tension supported by the tops of the micropillars. Gray traces, individual line scans; bold trace, mean; shaded bands, SEM (thinner band) and SD (thicker). n = 19. **b,** The same line-scan analysis for the membrane anchored control GH(L271E)-CAAX, whose FRET ratio does not track the fibronectin/pillar periodicity, confirming the membrane tension dependence of the signal in (A). Gray traces, individual line scans; bold trace, mean; shaded bands, SEM (thinner) and SD (thicker). n = 11. **c,** Scatter plots of the FRET ratio for CAG-SurForce0.5 measured across substrate geometries: micropillars of two heights (2 µm and 4 µm), each sampled at the micropillar top (n = 137 and 98) versus the inter-pillar region (n = 135 and 56), plus flat fibronectin micropatterned glass (n = 70) and inter-patterned glass regions (n = 55). The −ΔR/R0 is significantly higher at the tops of the micropillars than in the inter-pillar regions for both pillar heights, whereas the flat micropatterned and inter-patterned glass regions do not differ from each other. Kruskal-Wallis’s test; ns, not significant; **p < 0.02, ***p < 0.001.

**Supplementary Fig. 9:**
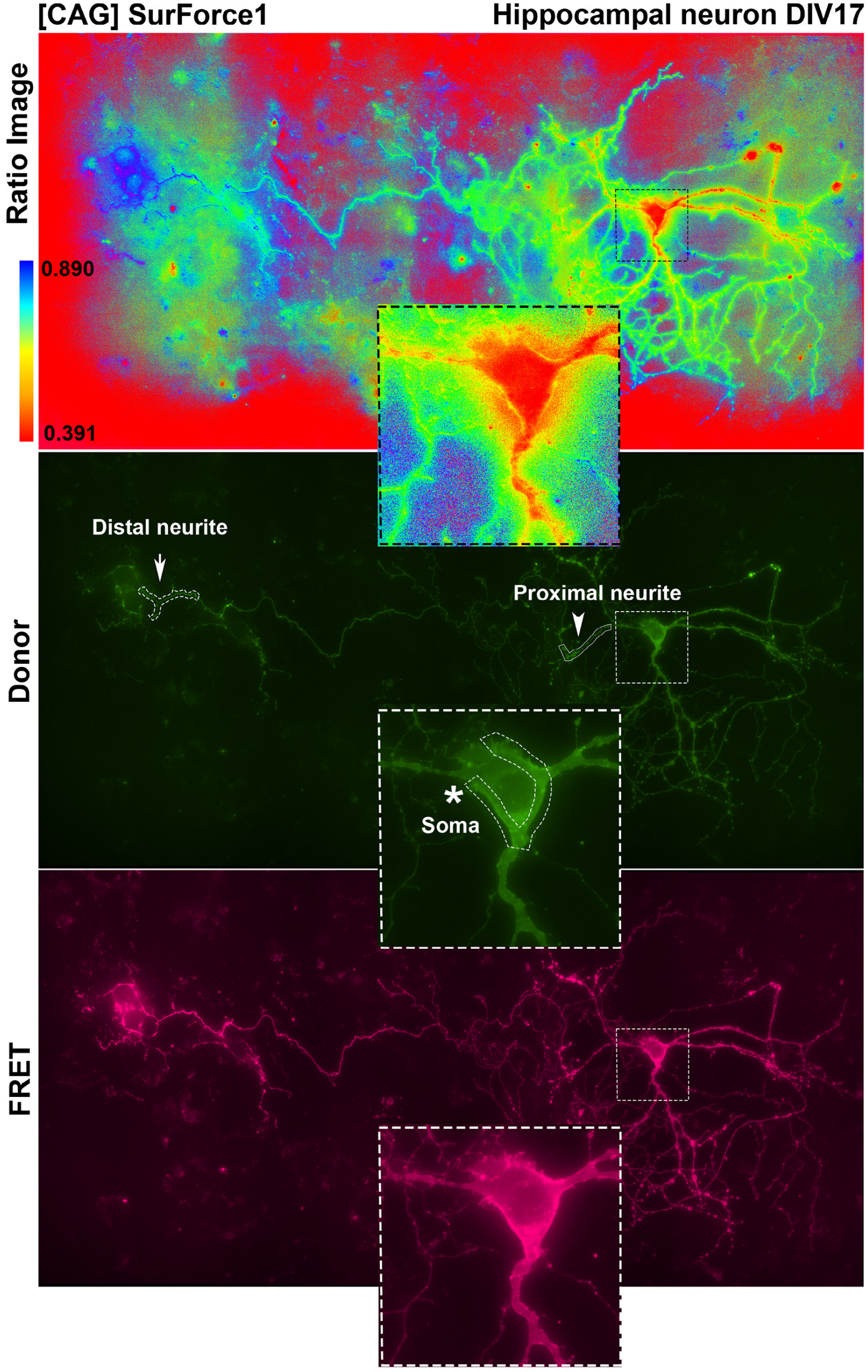
Representative regions of interest (ROIs) used to quantify the FRET ratio in the soma, proximal, and distal neurite compartments. For a representative CAG-SurForce1 expressing hippocampal neuron at DIV17, the ratio image (pseudocolor; scale 0.391–0.890) was derived from the donor fluorescent image (green) and the FRET fluorescent image (magenta) using imageJ ratio plus plugin. Dashed outlines and labels illustrate the ROIs used for the compartmental quantification in Fig. 4; a distal neurite (arrow), a proximal neurite (arrowhead), and the soma (asterisk). Boxed regions are magnified as insets to show the ROI placement of the soma.

**Supplementary Fig. 10:**
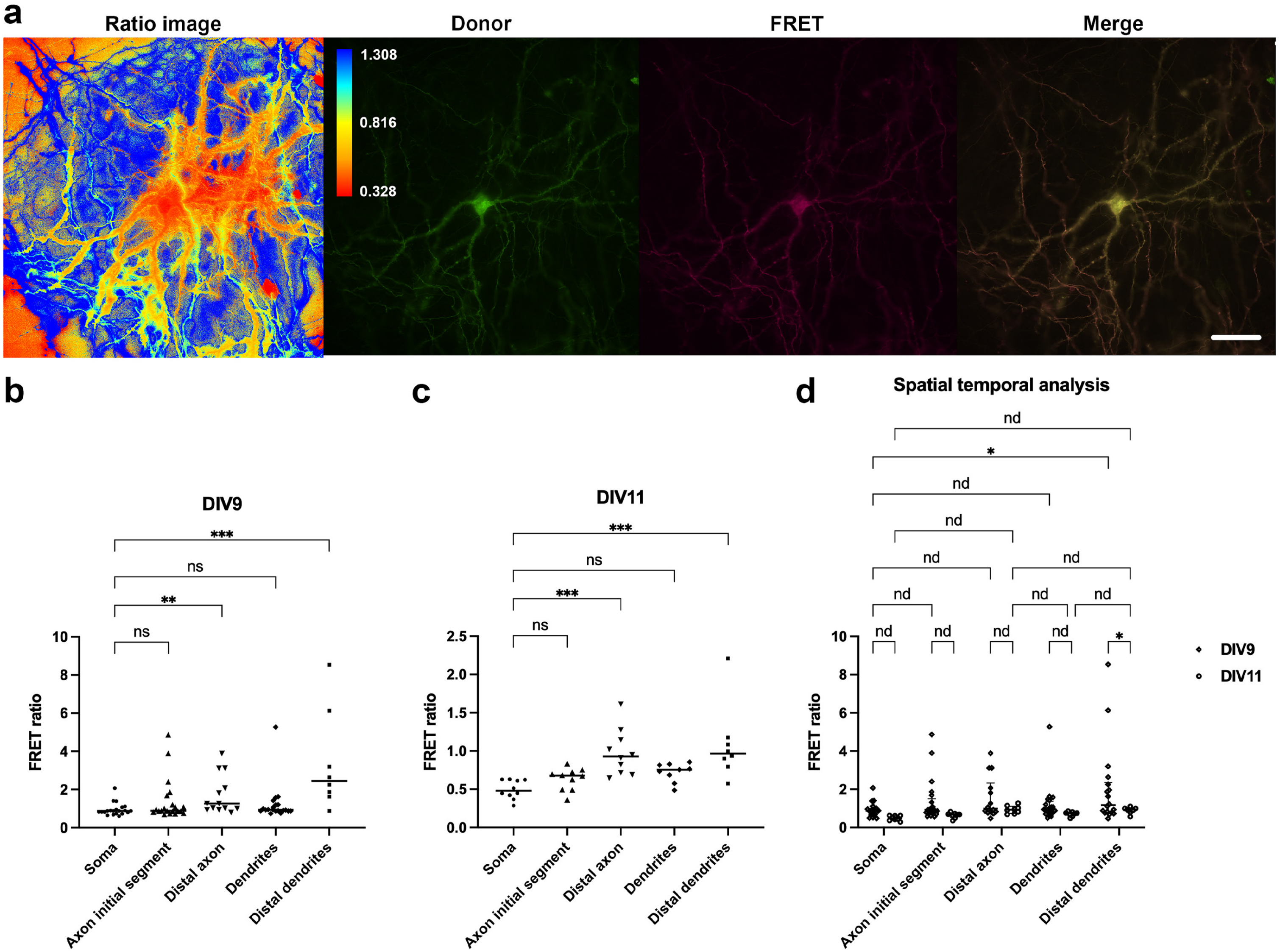
CAG-SurForce1 reveals the same compartmental FRET ratio gradient in hippocampal neurons as UbC-SurForce1. **a,** Representative micrographs of CAG-SurForce1 expressing hippocampal neurons shown as the ratio image (pseudocolor; scale 0.328–1.308), the donor fluorescent image (green), the FRET fluorescent image (magenta), and the merge image. Scale bar, 100 µm. **b, c,** FRET ratio quantified across five neuronal compartments, i.e. soma, axon initial segment, distal axon, dendrites, and distal dendrites at DIV9 (n = 21) (**b**) and DIV11 (n = 10) (**c**). The FRET ratio is significantly higher in the distal axon and distal dendrites than in the soma, whereas the axon initial segment and proximal dendrites do not differ from the soma. Each point is one neuron; bars, median ± interquartile; ns, not significant; **p < 0.02; ***p < 0.001. In a subset of DIV9 neurons, tiled imaging was used to measure FRET ratios in distal axons (n = 13) and distal dendrites (n = 8) extending more than 500 µm from the soma. In a subset of DIV11 neurons, tiled imaging was used to measure FRET ratios in proximal (n = 9) and distal (n = 8) dendrites. **d,** Spatial-temporal analysis comparing the FRET ratio in each compartment between DIV9 (filled diamonds) and DIV11 (open circles). Most compartments did not differ significantly between the two timepoints, with a significant DIV9 versus DIV11 difference at the distal dendrites (*); across compartments, the indicated cross-stage comparison also reached significance (*), while the remaining comparisons were not significant (nd). Each point is one neuron; bars, median ± interquartile; nd, no significant difference; *p < 0.05. n = 8-21 cells per group.

**Supplementary Fig. 11:**
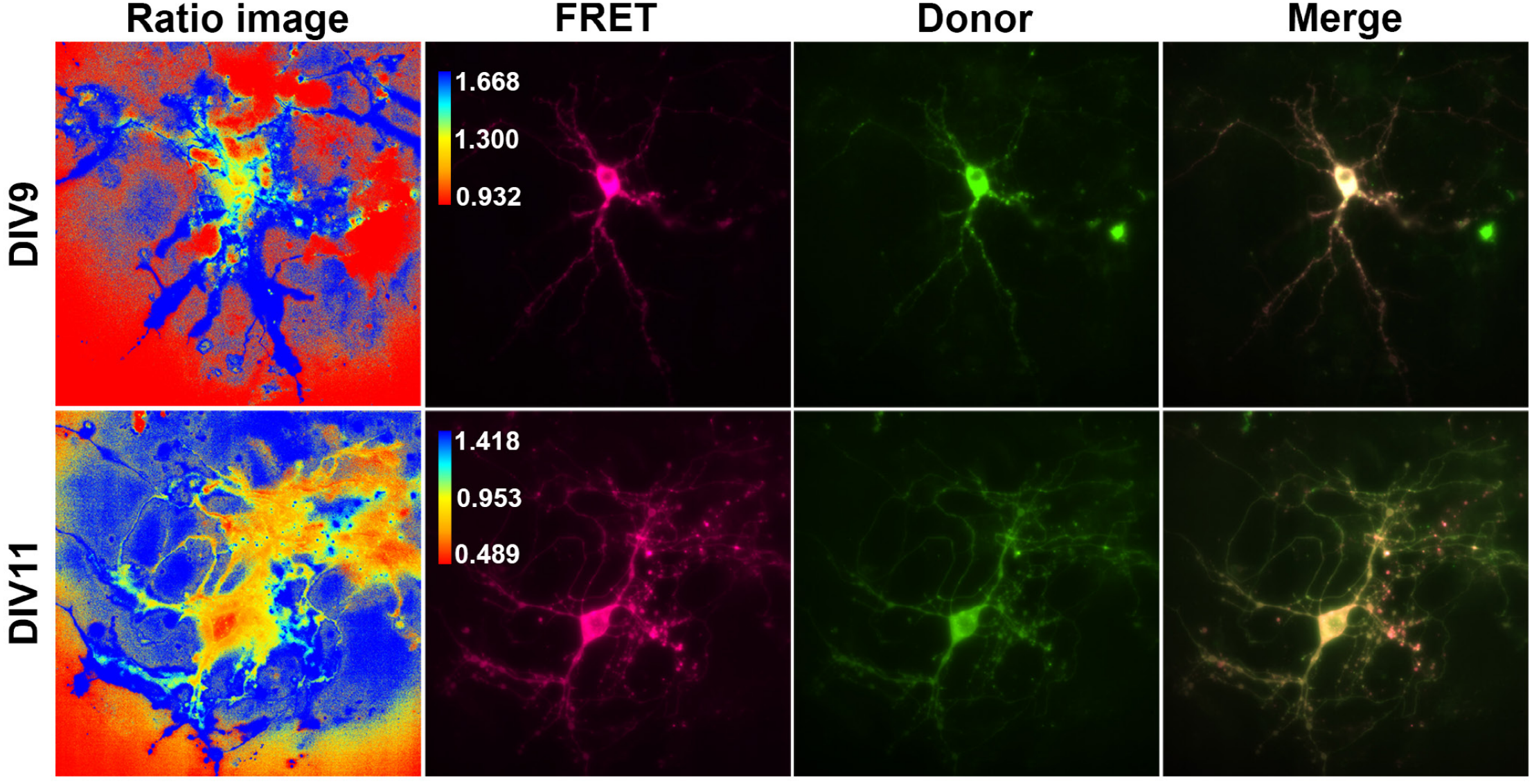
Representative CAG-SurForce1 imaging in hippocampal neurons at DIV9 and DIV11. Representative CAG-SurForce1 expressing hippocampal neurons imaged at DIV9 (top row) and DIV11 (bottom row), shown as the Ratio image (pseudocolor; scale 0.932–1.668 for DIV9 and 0.489–1.418 for DIV11), the FRET fluorescence (magenta), the donor fluorescence (green), and the merge image. These example images correspond to the compartmental FRET ratio quantifications in Supplementary Fig. 10.

**Supplementary Fig. 12:**
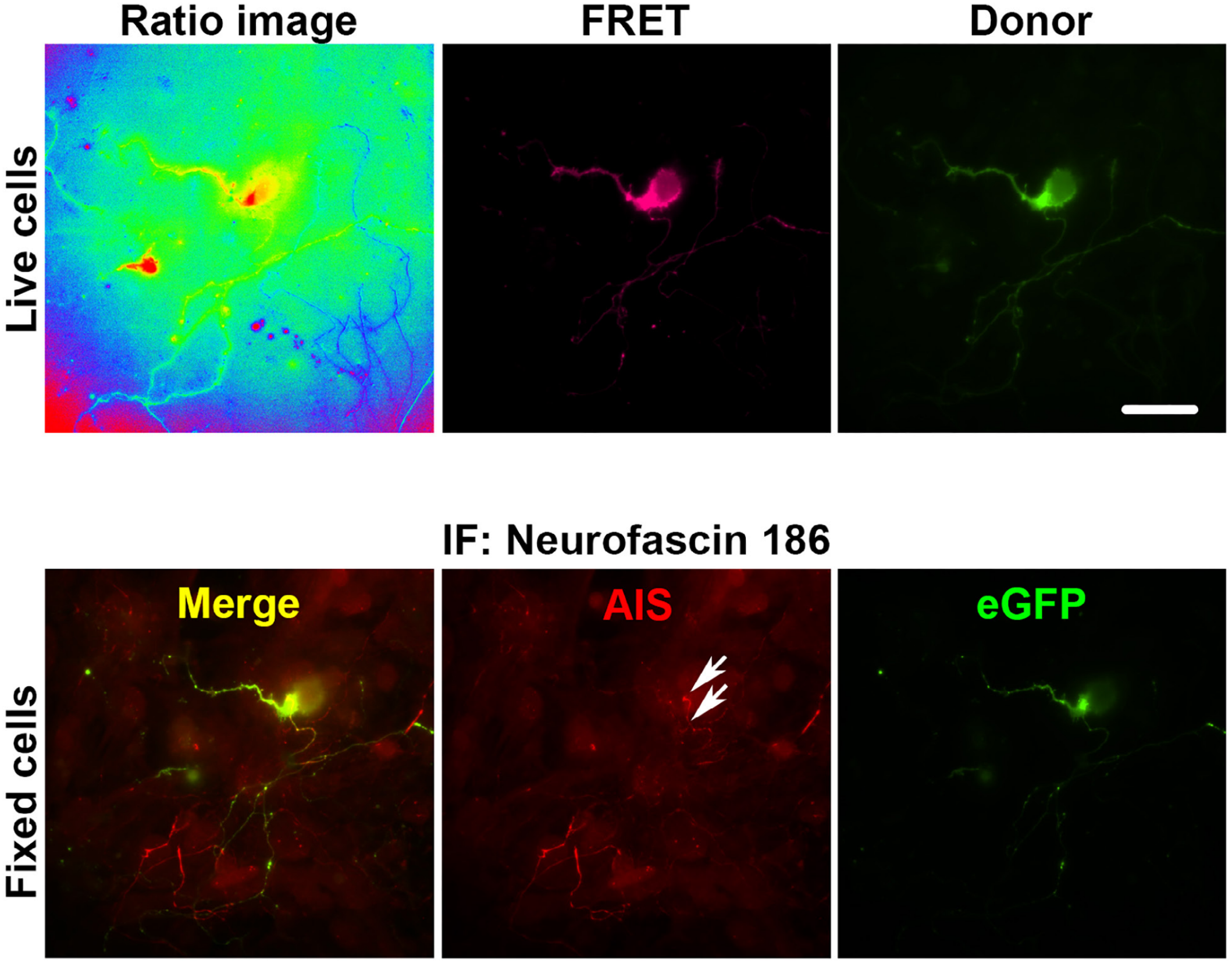
Post-hoc immunostaining for the axon initial segment marker Neurofascin 186 identifies the axon of imaged neurons. Top row (live cells): the same neuron field imaged live as the ratio image (pseudocolor), the FRET fluorescence (magenta), and the donor fluorescence (green). Bottom row (fixed cells): after live imaging, the same cells were fixed and immunostained for Neurofascin 186 (NF186), an AIS marker, shown as the merge, the AIS channel (red; arrows mark the NF186-positive axon initial segment), and eGFP (green, SurForce). Registering the live cell ratio images to the post-hoc AIS staining allowed the axon and therefore the axonal versus dendritic compartments to be unambiguously identified for the compartmental analyses in Supplementary Figure 10. Scale bar, 100 µm.

**Supplementary Fig. 13:**
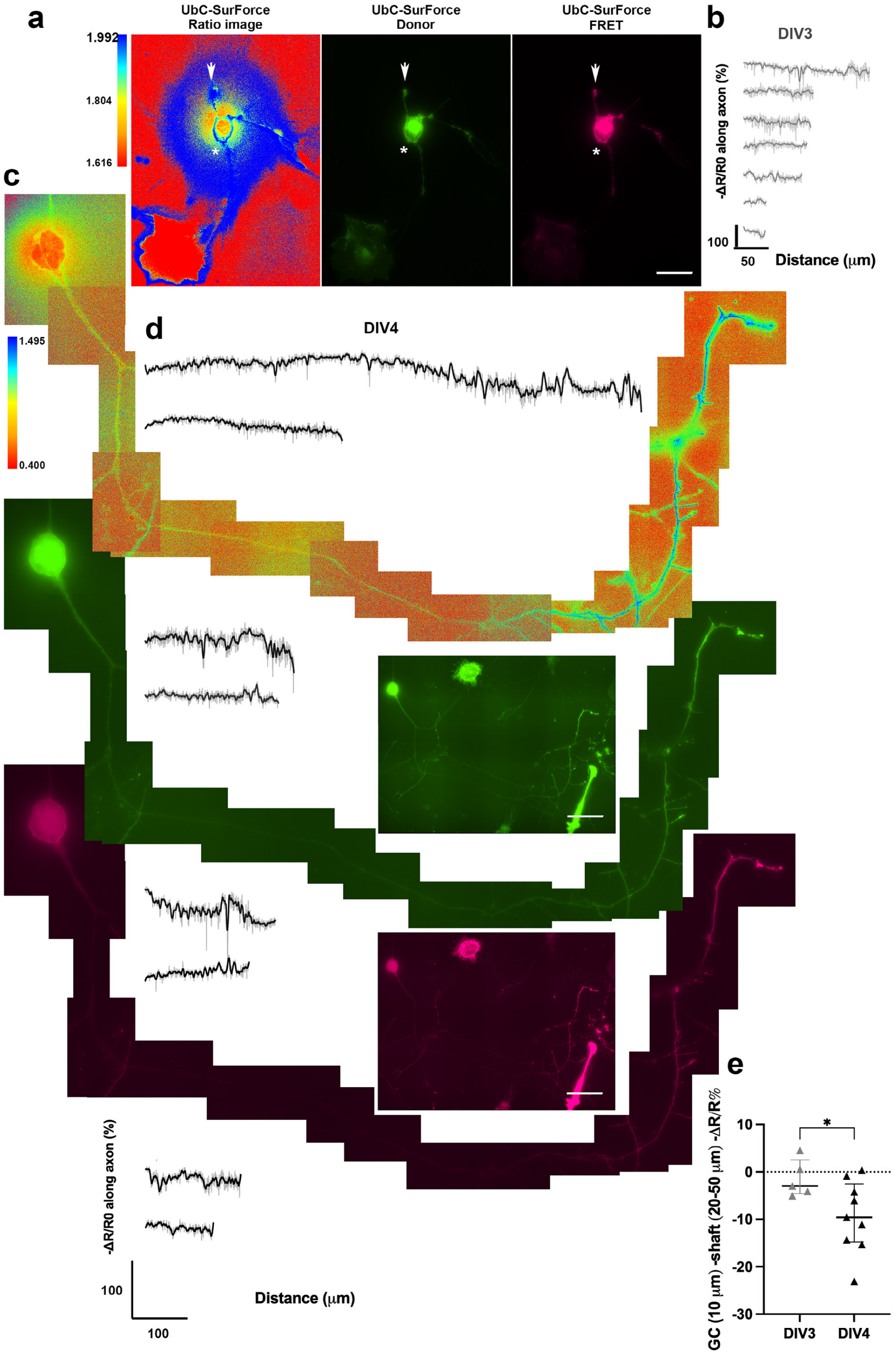
UbC-SurForce1 reveals a soma to growth cone FRET ratio difference in DRG neurons, confirming the gradient seen in hippocampal neurons. **a,** Representative ratiometric micrograph of a DRG neuron expressing UbC-SurForce1 at DIV3. The ratio image (pseudocolor; calibration bars at left) was derived from the donor fluorescent image (green), and the FRET fluorescent image (magenta) using imageJ analysis. Arrows mark the growth cone and asterisks mark the soma. Scale bar, 100 µm. **b,** Tracing of the −ΔR/R0 from the soma, proximal axon, to distal axon for UbC-SurForce1 at DIV3. Gray lines represent the raw recordings, while black lines represent the spike-filtered data. **c,** Representative stitched ratiometric micrographs of a DRG neuron expressing UbC-SurForce1 at DIV4. The magnified micrographs along the axon were shown with the whole visual field of donor and FRET fluorescent images as reference. Scale bar, 200 µm. **d,** Tracing of the −ΔR/R0 from the soma, proximal axon, to distal axon for UbC-SurForce1 at DIV4. Gray lines represent the raw recordings, while black lines represent the spike-filtered data. **e,** In a subset of axons, the growth cone could be distinguished from the shaft (n = 5 at DIV3 and n = 9 at DIV4). The difference in −ΔR/R0 between the growth-cone (10µm) and the shaft (20-50µm) −ΔR/R0 at DIV3 versus DIV4; the −ΔR/R0 was significantly higher at DIV4, indicating the developmental emergence of a distal neurite to growth-cone membrane tension gradient. Each point is one neuron; bars, median; **p < 0.02.

**Supplementary Fig. 14:**
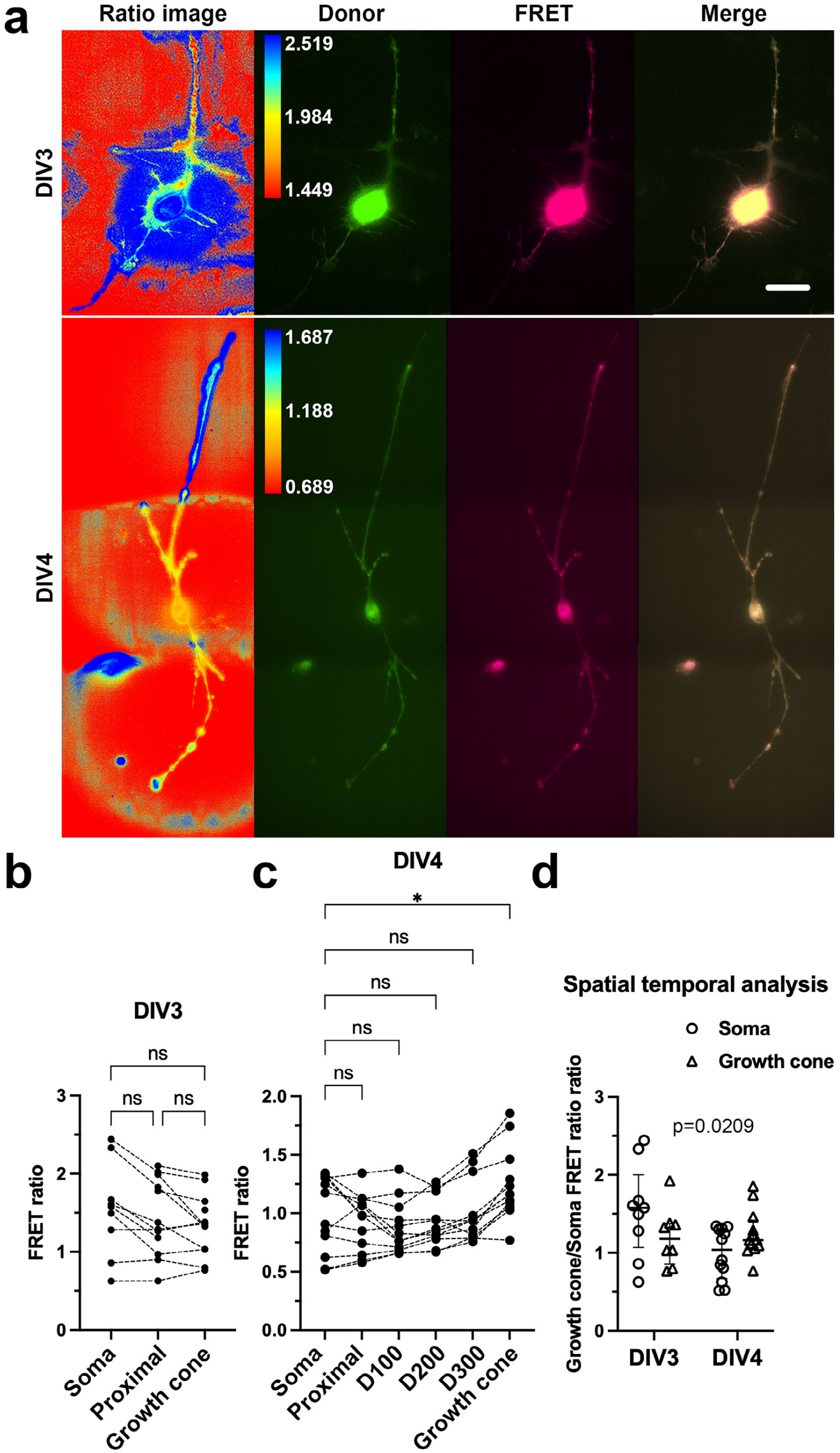
CAG-SurForce1 reproduces the developmental soma to growth-cone FRET ratio gradient in DRG neurons. **a,** Representative CAG-SurForce1 expressing dorsal root ganglion (DRG) neuron imaged at DIV3 (top; FRET ratio scale 1.449–2.519) and DIV4 (bottom; scale 0.689–1.687), shown as the ratio image (pseudocolor), the donor fluorescence (green), the FRET fluorescence (magenta), and the merge image. Scale bar, 100 µm. **b, c,** Plots of the FRET ratio measured at different subcellular compartments along the neuron at DIV3 (**b**; soma, proximal, and growth cone) (n = 9) and DIV4 (**c**; soma, proximal, three intermediate positions along the neurite at [∼100/200/300 µm] (D100, D200, D300), and the growth cone) (n = 12). At DIV3 the positions did not differ, whereas at DIV4 the growth cone showed a significantly higher FRET ratio than the soma, with the intermediate positions not significantly different from the soma. Each point is one neuron; ns, not significant; *p < 0.05. **d,** Spatial-temporal analysis comparing the soma (circles) and growth-cone (triangles) FRET ratios at DIV3 versus DIV4. The soma versus growth-cone relationship differed significantly between the two timepoints (two-way ANOVA mixed-effect analysis, p = 0.0209), consistent with the developmental emergence of the gradient seen with UbC-SurForce1 in Supplementary Fig. 13. Each point is one neuron; bars, median ± interquartile. n = 9-12.

**Supplementary Fig. 15:**
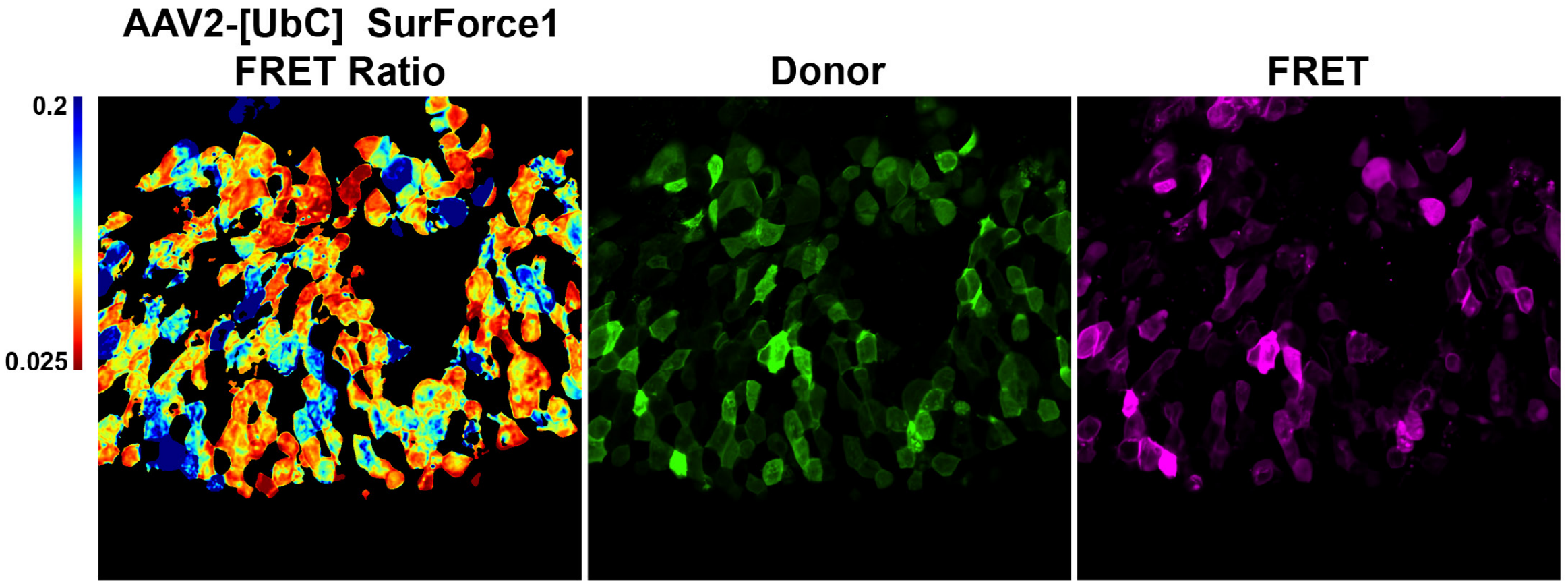
FRET ratio imaging of SurForce1 in fetal mouse colon transduced with AAV2-UbC-SurForce1. Confocal images of E15.5 fetal mouse colon transduced with AAV2-UbC-SurForce1, acquired perpendicular to the plane of the epithelial layer. Middle, donor channel (green). Right, FRET channel (acceptor emission under donor excitation; magenta). Left, pseudocolored FRET ratio map (FRET/donor), calculated pixel by pixel. Before the ratio was calculated, a constant background measured in a cell-free region was subtracted (55 gray levels for donor, 53 for FRET). The ratio is shown on a scale from 0.02 to 0.20, with low ratios in red and high ratios in blue; values outside this range are clipped to the end colors. Transduced cells show heterogeneous FRET ratios across the tissue.

**Supplementary Fig. 16.**
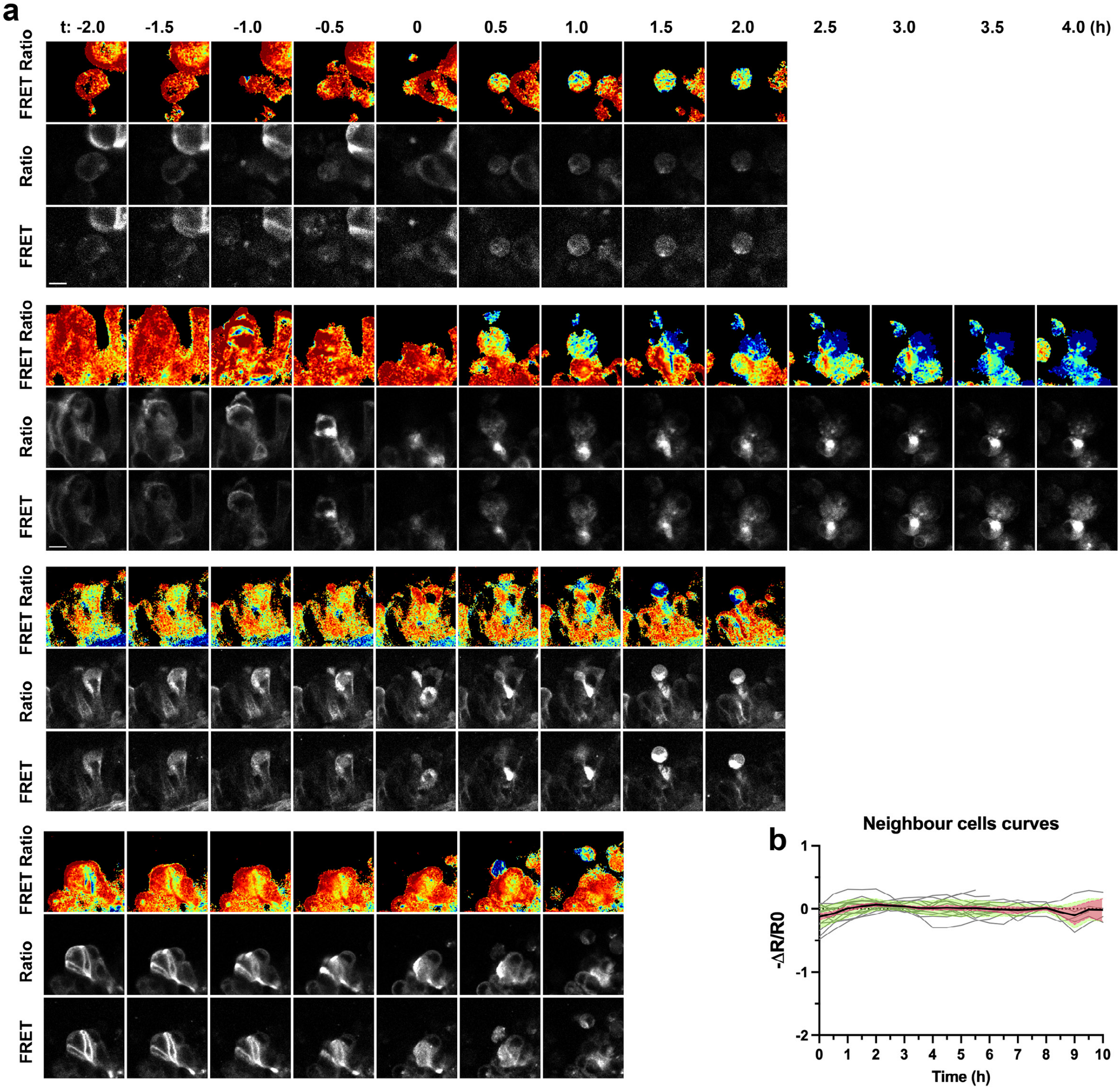
: FRET dynamics during epithelial cell extrusion in the mouse embryonic colon. **a,** Representative time-lapse image sequences showing changes in FRET signals during epithelial cell extrusion. Each three-row group displays pseudocolored FRET-ratio maps (top) and the corresponding donor-channel (middle) and FRET-channel (bottom) fluorescence images. Sequences are temporally aligned to cell extrusion (t = 0 h), with acquisition times indicated above the images. The examples illustrate changes in cell morphology and the spatial distribution of FRET signals before, during, and after extrusion. Blank positions indicate time points not shown for the corresponding sequence. Scale bars, 20 μm. These images were acquired from the same sample shown in Fig. 5b-5c. **b,** FRET ratio plots of epithelial cells that did not extrude and maintained their columnar morphology. A subset of the cells could not be tracked to the end of the imaging period because they left the imaging planes. n = 14.

**Supplementary Fig. 17:**
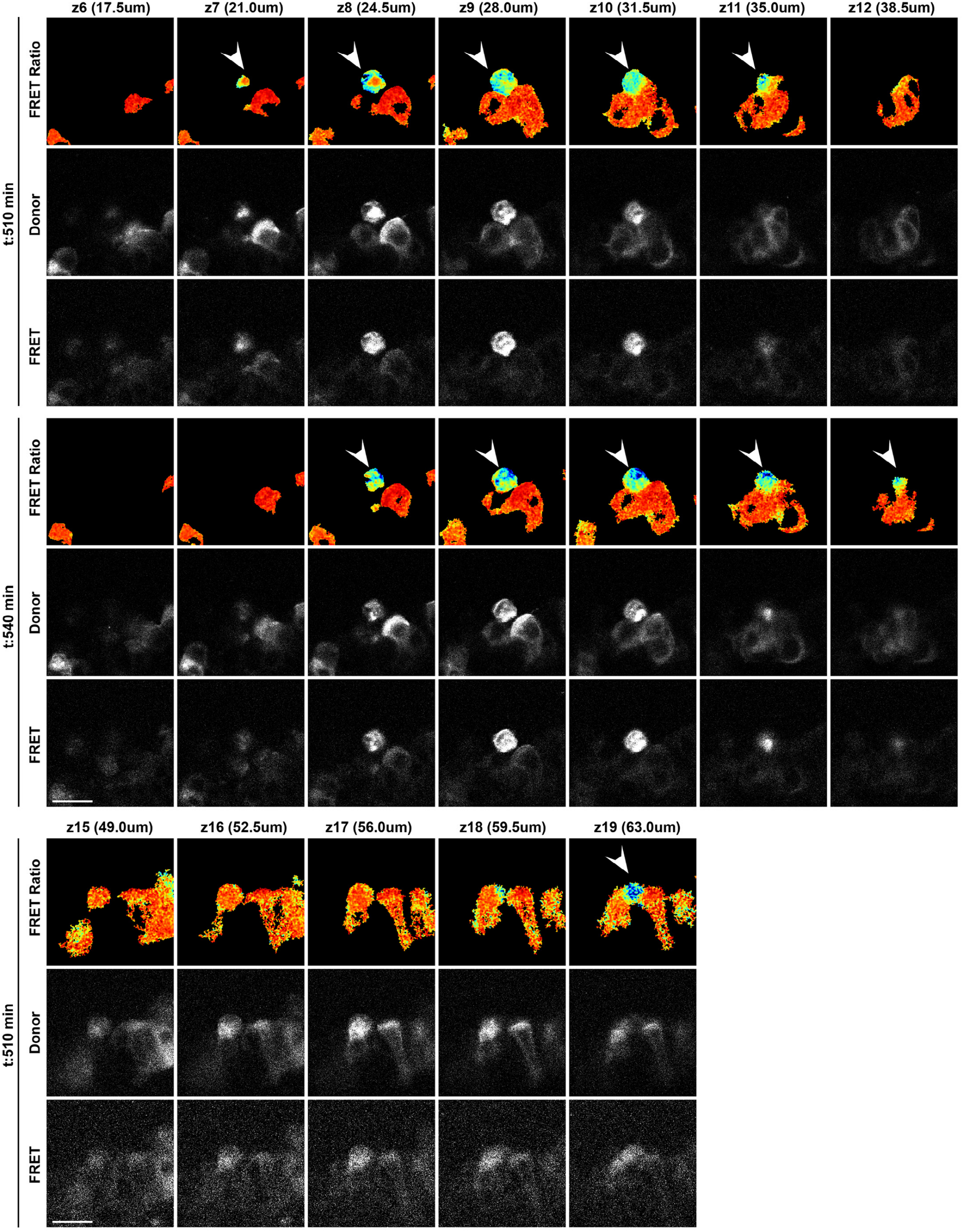
Optical sections showing FRET signals during epithelial cell extrusion in the mouse embryonic colon. Representative optical sections displaying pseudocolored FRET-ratio maps and corresponding donor- and FRET-channel fluorescence images. The upper and middle image groups show sections z6–z12 (17.5–38.5 μm) at 510 and 540 min, respectively; the lower group shows deeper sections, z15–z19 (49.0–63.0 μm), at 510 min. Optical section numbers and axial positions are indicated above the columns, with a spacing of 3.5 μm between consecutive sections. Arrowheads highlight cells undergoing extrusion across the indicated optical sections. Scale bars, 20 μm. These images were acquired from the same samples shown in Fig. 5e and Supplementary video 3.

**Supplementary Table 1.** List of membrane tension indicator designs tested in this study.

| **Indicator design name** | **Mechanosensitive receptor used in design** | **FRET pair or FP used in design** | **Promoter used in design** | **Approximate percentage of cells with plasma membrane-localized pattern in HEK293T/17 culture** | **Indicator response under hypotonic stimulation in HEK cells** |
|---|---|---|---|---|---|
| **hPtHR-CY** | Human PtHR1 | mCerulean3/ cp173Venus2 | Chicken b-actin | 60% | No response |
| **hPtHR-K240M-CY** | Human PtHR1-K240M | mCerulean3/ cp173Venus2 | Chicken b-actin | 0% | Not tested |
| **hPtHR1-K240M-cpG** | Human PtHR1-K240M | cpGFP | Chicken b-actin | 70% | Slight decrease possibly due to motion artifact |
| **hGPR68-D67N-E149Q-CY** | Human GPR68-D67N-E149Q | mCerulean3/ cp173Venus2 | Chicken b-actin | 70% | Slight increase before stimulation? |
| **hH1R-D107N-CY** | Human H1R-D107N | mCerulean3/ cp173Venus2 | Chicken b-actin | 70% | No response |
| **hAT1R-R167A-CY** | Human AT1R-R167A | mCerulean3/ cp173Venus2 | Chicken b-actin | 30% | No response |
| **hB2K-F286Y-CY** | Human B2K-F286Y | mCerulean3/ cp173Venus2 | Chicken b-actin | 65% | No response |
| **hA2A-E169A-CY** | Human A2A-E169A | mCerulean3/ cp173Venus2 | Chicken b-actin | <10% | Not tested |
| **hAPLNR-R168A-CY** | Human APLNR-R168A | mCerulean3/ cp173Venus2 | Chicken b-actin | 50% | No response |
| **hM3R-Y149C-A239G-CY** | Human M3R-Y149C-A239G | mCerulean3/ cp173Venus2 | Chicken b-actin | <10% | Not tested |
| **hS1PR1-R120A-CY** | Human S1PR1-R120A | mCerulean3/ cp173Venus2 | Chicken b-actin | 70% | No response |
| **hS1PR3-R114A-CY** | Human S1PR3-R114A | mCerulean3/ cp173Venus2 | Chicken b-actin | 80% | No response |
| **hAQP4-CY** | Human AQP4 | mCerulean3/ cp173Venus2 | Chicken b-actin | 45% | No response |
| **mGPR68-cpG** | Mouse GPR68 | cpGFP | Chicken b-actin | No fluorescence detected | Not tested |
| **mGPR68-CY** | Mouse GPR68 | mCerulean3/ cp173Venus2 | Chicken b-actin | 70% | No response |
| **mGPR68-GR** | Mouse GPR68 | mWatermelon/ mScarlet | Chicken b-actin | 70% | No response |
| **mGPR68-icl23-CY** | Mouse GPR68 | mCerulean3/ cp173Venus2 *inserted in intracellular loop2 and loop3 | Chicken b-actin | No fluorescence detected | Not tested |
| **hTREK1-CY** | Human TREK1 | mCerulean3/ cp173Venus2 | Chicken b-actin | 70% | Slight decrease in FRET ratio |
| **hTREK2-CY** | Human TREK2 | mCerulean3/ cp173Venus2 | Chicken b-actin | 70% | No response |
| **hTREK2-NC-CY** | Human TREK2 | mCerulean3/ cp173Venus2 *inserted in N-ter and C-ter | Chicken b-actin | <5% | Not tested |
| **hTRAAK1-CY** | Human TRAAK1 | mCerulean3/ cp173Venus2 | Chicken b-actin | Punctate in cytosol | Not tested |
| **lPiezo2-cpG** | Lynx Piezo2 | cpGFP | Chicken b-actin | 0% | Not tested |
| **lPiezo2-CY** | Lynx Piezo2 | mCerulean3/ cp173Venus2 | Chicken b-actin | 0% | Not tested |
| **pPiezo1-cpG** | Puma Piezo1 | cpGFP | Chicken b-actin | 0% | Not tested |
| **pPiezo1-CY** | Puma Piezo1 | mCerulean3/ cp173Venus2 | Chicken b-actin | 0% | Not tested |
| **sPiezo1-cpG** | Sparrow Piezo1 | cpGFP | Chicken b-actin | 0% | Not tested |
| **ECM-Actin-1** | FnBP-VinTS-elastic-Tubby-FH2 | VinTS | Chicken b-actin | 0% | Not tested |
| **ECM-Actin-2** | FnBP-VinTS-PH-FH2 | VinTS | Chicken b-actin | 0% | Not tested |
| **BAR-Actin-1** | BAR-VinTS-PH-FH2 | VinTS | Chicken b-actin | 0% | Not tested |
| **BAR-CoChR** | BAR-VinTS-PH-CoChR | VinTS | Chicken b-actin | 0% | Not tested |
| **BAR-Actin-2** | BAR-VinTS-PH-ABD | VinTS | Chicken b-actin | 0% | Not tested |
| **Glycoprotein-Actin1** | CEACAM21-Syt1N-VinTS-PH-ABD | VinTS | Chicken b-actin | 0% | Not tested |
| **Glycoprotein-Actin2** | CEACAM21-Syt1N-VinTS-PH-FH2 | VinTS | Chicken b-actin | 0% | Not tested |
| **hPtHR1-GH** | Human PtHR1 | eGFPmu/ HaloTag7 | CAG | 50% | No response |
| **hPtHR1-K240M-GH** | Human PtHR1-K240M | eGFPmu/ HaloTag7 | CAG | 70% | No response |
| **mGPR68-GH** | Mouse GPR68 | eGFPmu/ HaloTag7 | CAG | 50% | Slight increase in FRET ratio |
| **mGPR68-D67N-E149Q-GH** | Mouse GPR68-D67N-E149Q | eGFPmu/ HaloTag7 | CAG | 50% | No response |
| **hTREK1-GH** | Human TREK1 | eGFPmu/ HaloTag7 | CAG | 75% | Decrease in FRET ratio |
| **hTREK1-GR** | Human TREK1 | mWatermelon/ mScarlet | CAG | 75% | No response |
| **hTREK1-A286F-GH** | Human TREK1-A286F | eGFPmu/ HaloTag7 | CAG | 70% | Subtle decrease FRET ratio |
| **SurForce0.5** | Human TREK1 | mEGFP/ HaloTag7-L271E | CAG | 70% | Significant decrease FRET ratio |
| **hTREK1-Y284W-GH-L271E** | TREK1-Y284W | mEGFP/ HaloTag7-L271E | CAG | 70% | No response |
| **hTREK1-D267L-GH-L271E** | TREK1-D267L | mEGFP/ HaloTag7-L271E | CAG | 70% | No response |
| **hTREK1-I110D-GH-L271E** | TREK1-I110D | mEGFP/ HaloTag7-L271E | CAG | 70% | Decrease FRET ratio |
| **SurForce1** | TREK1-TREK1 (dimer) | mEGFP/ HaloTag7-L271E | CAG | 70% | Significant decrease in FRET ratio |
| **SurForce1** | TREK1-TREK1 (dimer) | mEGFP/ HaloTag7-L271E | UbC | 70% | Significant decrease in FRET ratio |
| **hTREK1-GH(L271E)-hTREK1** | TREK1-TREK1 (dimer) | mEGFP/ HaloTag7-L271E (both in first TREK1) | CAG | 70% | Unpredictable baseline but hypotonic induced decrease in FRET ratio |
| **CoChR-GH(L271E)** | CoChR | mEGFP/ HaloTag7-L271E | CAG | Not tested | Not tested |
| **mGPR68-GH(L271E)** | mGPR68 | mEGFP/ HaloTag7-L271E | CAG | 70% | No response |
| **hElkin1-GH(L271E)** | Human Elkin1 | mEGFP/ HaloTag7-L271E | CAG | 50% | Slight increase in FRET ratio |
| **hElkin1-CY** | Human Elkin1 | mCerulean3/ cp173Venus2 | CAG | 50% | Not tested |
| **GH(L271E)-CAAX** | None, but with a membrane anchor, CAAX, as a negative control design | mEGFP/ HaloTag7-L271E | CAG | 50% | No response |
| **CY-CAAX** | None, but with a membrane anchor, CAAX, as a negative control design | mCerulean3/ cp173Venus2 | CAG | 50% | No response |
| **hB2K-GH(L271E)** | Human B2K | mEGFP/ HaloTag7-L271E | CAG | 80% | No response |
| **hH1R-GH(L271E)** | Human H1R | mEGFP/ HaloTag7-L271E | CAG | 80% | No response |
| **hTREK1-GH(L271E)-hTREK1-GH(L271E)** | TREK1-TREK1 | mEGFP/ HaloTag7-L271E (FRET pair in both TREK1) | CAG | 65% | Decrease in FRET ratio |
| **hTRAAK1-GH(L271E)** | hTRAAK1 | mEGFP/ HaloTag7-L271E | CAG | 0% | Not tested |
| **G-rigid-H(L271E)-CAAX** | None, but with a membrane anchor, CAAX, as a negative control design | mEGFP/ HaloTag7-L271E | CAG | 50% | No response |

**Supplementary Table 2.** SurForce protein sequences.

| **Indicator name** | **Protein sequence** |
|---|---|
| **SurForce0.5** | MGYPYDVPDYAGGMINVMKWKTVSTIFLVVVLYLIIGATVFKALEQPHEISQRTTIVIQKQTFISQHSCVNSTELDELIQQIVAAINAGIIPLGNTSNQISHWDLGSSFFFAGTVITTIGFGNISPRTEGGKIFCIIYALLGIPLFGFLLAGVGDQLGTIFGKGIAKVEDTFIKWNVGSMVSKGEELFTGVVPILVELDGDVNGHKFSVSGEGEGDATYGKLTLKFICTTGKLPVPWPTLVTTLTYGVQCFSRYPDHMKQHDFFKSAMPEGYVQERTIFFKDDGNYKTRAEVKFEGDTLVNRIELKGIDFKEDGNILGHKLEYNYNSHNVYIMADKQKNGIKVNFKIRHNIEDGSVQLADHYQQNTPIGDGPVLLPDNHYLSTQSKLSKDPNEKRDHMVLLEFVTAAGITLGMDELYKGSGSQTKIRIISTIIFILFGCVLFVALPAIIFKHIEGWSALDAIYFVVITLTTIGFGDYVAGGSDIEYLDFYKPVVWFWILVGLAYFAAVLSMIGDWLRVISKKTKEEVGEFRAHAAEWTANVSGGIGTGFPFDPHYVEVLGERMHYVDVGPRDGTPVLFLHGNPTSSYVWRNIIPHVAPTHRCIAPDLIGMGKSDKPDLGYFFDDHVRFMDAFIEALGLEEVVLVIHDWGSALGFHWAKRNPERVKGIAFMEFIRPIPTWDEWPEFARETFQAFRTTDVGRKLIIDQNVFIEGTLPMGVVRPLTEVEMDHYREPFLNPVDREPLWRFPNELPIAGEPANIVALVEEYMDWLHQSPVPKLLFWGTPGVLIPPAEAARLAKSLPNCKAVDIGPGENLLQEDNPDLIGSEIARWLSTLEISGGGSGGTGGKSRITSEGEYIPLDQIDINVGGSGGTFCYENEV |
| **SurForce1** | MGYPYDVPDYAGGMINVMKWKTVSTIFLVVVLYLIIGATVFKALEQPHEISQRTTIVIQKQTFISQHSCVNSTELDELIQQIVAAINAGIIPLGNTSNQISHWDLGSSFFFAGTVITTIGFGNISPRTEGGKIFCIIYALLGIPLFGFLLAGVGDQLGTIFGKGIAKVEDTFIKWNVGSMVSKGEELFTGVVPILVELDGDVNGHKFSVSGEGEGDATYGKLTLKFICTTGKLPVPWPTLVTTLTYGVQCFSRYPDHMKQHDFFKSAMPEGYVQERTIFFKDDGNYKTRAEVKFEGDTLVNRIELKGIDFKEDGNILGHKLEYNYNSHNVYIMADKQKNGIKVNFKIRHNIEDGSVQLADHYQQNTPIGDGPVLLPDNHYLSTQSKLSKDPNEKRDHMVLLEFVTAAGITLGMDELYKGSGSQTKIRIISTIIFILFGCVLFVALPAIIFKHIEGWSALDAIYFVVITLTTIGFGDYVAGGSDIEYLDFYKPVVWFWILVGLAYFAAVLSMIGDWLRVISKKTKEEVGEFRAHAAEWTANVSAAAGSGGSGGSTGGSSGSSGSMINVMKWKTVSTIFLVVVLYLIIGATVFKALEQPHEISQRTTIVIQKQTFISQHSCVNSTELDELIQQIVAAINAGIIPLGNTSNQISHWDLGSSFFFAGTVITTIGFGNISPRTEGGKIFCIIYALLGIPLFGFLLAGVGDQLGTIFGKGIAKVEDTFIKWNVGSSQTKIRIISTIIFILFGCVLFVALPAIIFKHIEGWSALDAIYFVVITLTTIGFGDYVAGGSDIEYLDFYKPVVWFWILVGLAYFAAVLSMIGDWLRVISKKTKEEVGEFRAHAAEWTANVSGGIGTGFPFDPHYVEVLGERMHYVDVGPRDGTPVLFLHGNPTSSYVWRNIIPHVAPTHRCIAPDLIGMGKSDKPDLGYFFDDHVRFMDAFIEALGLEEVVLVIHDWGSALGFHWAKRNPERVKGIAFMEFIRPIPTWDEWPEFARETFQAFRTTDVGRKLIIDQNVFIEGTLPMGVVRPLTEVEMDHYREPFLNPVDREPLWRFPNELPIAGEPANIVALVEEYMDWLHQSPVPKLLFWGTPGVLIPPAEAARLAKSLPNCKAVDIGPGENLLQEDNPDLIGSEIARWLSTLEISGGGSGGTGGKSRITSEGEYIPLDQIDINVGGSGGTFCYENEV |

**Supplementary Video 1.** Spatiotemporal SurForce1 membrane tension readout of a HEK cell under multi-step hypotonic stimulations.

**Supplementary Video 2.** Spatiotemporal SurForce1 membrane tension readout of a HEK cell under membrane tether pulling via optical tweezers.

**Supplementary Video 3.** Spatiotemporal SurForce1 membrane tension readout of E15 mouse colon epithelial tissue during development.

**Supplementary Video 4.** Spatiotemporal SurForce1 membrane tension readout of E15 mouse colon epithelial folding in explant.

## Notes

### Summary of Updates

Text, figures, figure page formatting, methods, and citations have been revised for accuracy and consistency. The final concentration of JF585 dye applied in the culture media of embryonic colon explants has been corrected from 500 uM to 500 nM in Methods. The conclusions are unchanged.

